# Spatial characterization of immune cell rewiring by TLR 7-targeting nanoparticle immunotherapy underlying response and resistance in glioma models

**DOI:** 10.64898/2026.12.08.772389

**Authors:** Berin Boztepe, Jonas Scheck, Jawad Alaa Edeen, Lukas Hatscher, Ralph Sinn, Geetha Janarthana Babu, Manuel Fischer, Rupsa Jana, Noah Enbergs, Kianush Karimian-Jazi, Daniel Schwarz, Dennis A. Agardy, Amélie Wöllner, Victor Perez, Simone Jünger, Alexander R. Osidach, Chenchen Pan, Sarah Meister, Federica Ciamarone, Ferdinand Althammer, Isabel Poschke, Christian Schulz, Theresa Bunse, Lukas Bunse, Wolfgang Wick, Varun Venkataramani, Christel Herold-Mende, Christopher Rodell, Amir Abdollahi, Sabine Heiland, Denis Schapiro, Martin Bendszus, Michael Platten, Ina Weidenfeld, Michael O. Breckwoldt

## Abstract

**Background:** Gliomas are notoriously resistant towards therapeutic intervention including immunotherapy. Scarce T cell infiltration, the recruitment of blood-borne macrophages and microglia drive immunosuppression and establish an immunosuppressive tumor microenvironment (TME). Thus, overcoming resistance by targeting the TME and mechanistically deciphering how treatment spatiotemporally rewires the immune system, is essential to improve outcome.

**Methods:** We scrutinize cyclodextrin nanoparticles encapsulating resiquimod (CDNP-R848) in four syngeneic murine glioma models (Gl261, SB28, CT2A, 005) to characterize mechanisms of response and resistance based on spatial analysis with functional readouts. We leveraged a multimodal imaging platform consisting of *in vivo* MRI, correlative *ex vivo* whole brain tissue clearing followed by light-sheet microscopy and multiplexed immunofluorescence phenotyping.

**Results:** we show how CDNP-R848 rewires the cellular architecture of myeloid– and T cells across spatial scales. Specifically, our data reveals that response is driven by myeloid repolarization of blood-borne, CCR2^+^ macrophages which drive IL-12 dependent T cell recruitment via white matter tracts. We identify the corpus callosum and alveus as routes for immune cell recruitment. Resistance across models is characterized by large numbers of CD206^+^ M2-like macrophages, and a model-dependent depletion of intratumoral T cells. Mechanistically, adaptive immunity is required for tumor control, as Rag2^-/-^ mice show accelerated tumor progression and abrogation of CDNP-R848 therapeutic efficacy. Glioma regression was driven by IL-12 induction and depletion of IL-12 from the TME abrogated therapy response by inhibition of the IL-12/IL-10 axis.

**Conclusion:** We demonstrate that TLR7-activtion elicit myeloid repolarization in human macrophages, possibly enabling clinical translation of this myeloid-targeting immunotherapy.

**Key Points:**

- CDNP-R848 rewires the spatial organization of myeloid and T cells in the tumor microenvironment and adjacent brain regions.
- IL-12 induction is necessary for response and drives T cell dependent tumor control in the Gl261 model

**Importance of the study:**

- Various glioma models (Gl261, SB28, CT2A, 005) are systematically assessed for shared and divergent mechanisms of response and resistance towards macrophage-targeted immunotherapy
- We identify white matter tracts as recruitment pathways the glioma TME which need to be activated for effective response.

## Introduction

Cancer immunotherapies have revolutionized the therapeutic landscape across multiple hematopoietic malignancies and other cancer entities^1^. Multiple clinical studies have assessed immunotherapeutic interventions in brain tumors^2–4^, however, efficacy is still limited due to the structural organization with its highly immunosuppressive TME, that render immunotherapeutic interventions less effective^5^.

This challenge is particularly pronounced in gliomas, which are largely treatment refractory to immunotherapy such as checkpoint inhibition due to structural barriers and spatial compartmentalization^6,7^. A main limitation is the immunosuppressive TME, that drives T cell dysfunction and promotes tumor progression^8^. The most abundant immune cell subtype in the TME are tumor associated myeloid cells (TAMs), constituting up to 30% of the tumor mass and 80% of infiltrating leukocytes^9^. TAMs include blood-borne myeloid cells and resident microglia that reside in spatial niches, and shape immune responses, depending on functional state^10^. Due to their endogenous abundance and immunosuppressive features, several treatment routes have been developed to modulate the myeloid niche to enable anti-tumor activity^11^.

We have previously shown that the Toll like receptor (TLR) 7/8 agonist, CDNP-R848 potently re-polarizes TAMs to a proinflammatory phenotype leading to regression of established Gl261 gliomas^12,13^. In the present study we assess the generalizability of this treatment paradigm in four glioma models and analyze the mechanisms underlying response and resistance towards CDNP-R848 immunotherapy. Therefore, we focus on the spatial organization of the TME to decipher how architectural rewiring of immune cells enables antitumor immunity, and how immune cell distribution drives therapeutic response. To address this question, we established a spatial 3D-2D workflow to characterize tumor dynamics by magnetic resonance imaging (MRI), the main clinical imaging modality for brain tumors, correlated 3D whole brain light-sheet microscopy (LSM) following iDISCO clearing^14^ and *2D* multiplexed sequential immunofluorescence (SeqIF) microscopy^15^ assessing 13 immune cell subsets. These approaches were integrated to elucidate the spatio-temporal distribution of immune cell infiltration during immunotherapy and to assess the immune cell recruitment pathways across four different immunocompetent glioma models^16^. While the susceptible Gl261 model is characterized by a reduction of TAM accumulation upon CDNP-R848 treatment and T cell infiltration along white matter tracts, SB28, CT2A and 005 gliomas are infiltrated by a high abundance of immunosuppressive myeloid derived suppressor cells and scarce T cell infiltration. Our comparative study identifies mechanisms of response and shared resistance pathways across glioma models.

## Methods

### Animals

C57BL/6 mice (f/m,6–10 weeks old) were obtained from Janvier Laboratories or the Jackson Laboratory (B6.Cg-*Rag2^tm1.1Cgn^*/J, f/m,6–10 weeks old. Animals were maintained under specific and opportunistic pathogen-free (SOPF) conditions at the German Cancer Research Center (DKFZ) animal facility. Housing conditions were standardized with a 12-hour light/dark cycle and ad libitum access to food and water. Animals were monitored regularly for neurological signs, weight changes, and health status. Humane endpoints were applied, and animals were euthanized upon reaching predefined termination criteria. All procedures were conducted in accordance with guidelines of the Society for Laboratory Animal Science (GV-SOLAS), under ethical approval granted by the responsible authority (Regierungspräsidium Karlsruhe, Germany, permit no. G35-22).

### Glioma Models

Gl261 glioma cells were acquired from the National Cancer Institute. SB28-Ohlfest glioma cells (RRID:CVCL_A5ED) were obtained from the Leibniz Institute DSMZ (Braunschweig, Germany; Cat# ACC 880, RRID:SCR_001671). CT2A glioma cells were purchased from Sigma Aldrich. The GEMM-derived line 005 was kindly provided by Dr. SD Rabkin (MGH Boston, USA) and Dr. IM Verma (Salk Institute for Biological Studies, La Jolla, USA). Gl261, SB28 and CT2a cell lines were maintained in Dulbecco’s Modified Eagle Medium (DMEM) supplemented with 10% fetal bovine serum (FBS; Sigma-Aldrich), 100 U/mL penicillin, and 100 µg/mL streptomycin (both Sigma-Aldrich) at 37°C under a 5% CO₂ atmosphere. 005 cells were maintained in Advanced DMEM/F12 + 5ml GlutaMax + 1% N2 Supplement + 2 µg/ml Heparin + 1% P/S + 20 ng/µl rhEGF + 20 ng/µl FGFb. Prior to intracranial implantation, cells were used at passage numbers below ten.

### Tumor Cell Implantation

For tumor inoculation, mice were deeply anesthetized with a combination of 100 mg/kg ketamine and 20 mg/kg xylazine. Tumor cells were enzymatically dissociated from flasks using Accutase (Sigma-Aldrich) and resuspended in PBS. 1 × 10 Gl261, 5 × 10³ SB28, 5 × 10^4^ CT2A or 1 × 10 005 cells in 2 µL PBS were stereotactically injected into the basal ganglia using a Hamilton syringe (Stoelting). Injection coordinates relative to the bregma were 2 mm lateral and 1 mm anterior, with a depth of 3 mm from the dura. Analgesia was provided via subcutaneous injection of 10 mg/kg carprofen immediately and 24 hours post-surgery, followed by oral administration of the same dose for an additional 48 hours.

### Magnetic Resonance Imaging

MRI was performed at 9.4 Tesla (BioSpec 94/20 USR, Bruker BioSpin GmbH, Ettlingen, Germany), with a four-channel phased-array surface coil and gradients reaching up to 675 mT/m. Detailed information on sequences is listed in Supplementary Table 1. Tumor progression was monitored longitudinally by weekly T2-weighted MRI. Given the distinct tumor progression rates of each tumor model, imaging time points were adjusted accordingly: Gl261-bearing and 005-bearing animals were scanned at days 14, 21, and 28 post implantation, whereas SB28-bearing and CT2A-bearing mice were imaged at days 6, 13, and 20 (designated MRI 1, 2, and 3). Anesthesia was induced by 3% isoflurane and subsequently maintained at 1–1.5%. Imaging data were evaluated according to modified iRANO criteria as previously described^12,40^. Complete response was defined as 90% reduction in T2w tumor volume compared to baseline to account for gliotic changes as remnants of xenografting. DICOM images were analyzed using 3D Slicer (version 5.12.3; https://www.slicer.org/). Tumors were segmented into solid tumor, flow-void, and edema components using threshold-based segmentation and logical operations, followed by manual refinement.

### Therapeutic Intervention, Perfusion, and Tissue Processing

CDNP-R848 was synthesized as described previously^12,41^ (**Suppl. Table 2**). As no significant difference in tumor growth was observed between CDNP vehicle and untreated animals, these groups were pooled for subsequent analyses (**Suppl. Fig. 3**). Treatment schedules were adapted to the growth kinetics of each tumor model: Three intravenous injections of CDNP-R848 (100 µL per dose containing 0.2 mg R848 and 2.25 mg CDNP) were administered on days 14, 17, and 20 after xenografting in Gl261 or 005-tumor implantation. SB28-bearing and CT2A-bearing mice were treated earlier on days 7, 10, and 13 due to the more rapid tumor growth. Tissue collection was performed after lethal ketamine/xylazine administration by transcardial perfusion with PBS, followed by 4% paraformaldehyde (PFA).

### Whole-Brain Immunolabeling and Optical Clearing

Whole-brain immunolabeling and optical clearing were performed following an adapted iDISCO+ protocol and as previously described^14^. Primary antibodies (**Suppl. Table 3**) were diluted in PBS containing 0.2% Tween-20 (Sigma, P2287), 5% DMSO, and 3% goat serum, and samples were incubated for seven days at 37°C during gentle shaking. Then, samples were washed in PTw (PBS + 0.2% Tween-20). Secondary antibody incubation (**Suppl. Table 3**) was performed in PTw supplemented with 3% goat serum for seven days at 37°C, in the dark to minimize photobleaching. Optical clearing was initiated by dehydrating the samples through a graded methanol/PBS series (20%, 40%, 60%, 80%, and 100% twice), followed by an incubation in a 66:33 (vol/vol) dichloromethane (DCM)/methanol. Samples were transferred to ethyl cinnamate (ECI) for refractive index matching.

### Light-sheet microscopy

Light-sheet fluorescence microscopy was performed with an UltraMicroscope II or Blaze (Miltenyi Biotec, Bergisch Gladbach, Germany) equipped with a 4x MI Plan objective lens (NA 0.35, axial pixel size: 1.63 µm x 1.63 µm and a slice spacing of 5 µm along the z-axis). Images were recorded with using 470 nm, 560 nm, and 630 nm laser lines and an exposure time of 100 ms using a metal-oxide-semiconductor camera (sCMOS). Images were exported as TIFF stacks and stiched with a custom Fiji/ImageJ workflow (UltraMicroscope II), or the integrated stitching algorithm provided by the Blaze system.

### Post processing and Quantification of LSM Data

The tumor core was analyzed using a fully volumetric (3D, voxel-based) approach. White matter structures such as the corpus callosum, and the midbrain, were analyzed using a section-based (2D, ROI-based) approach.

Positively stained cells of the tumor core were segmented using an in-house pipeline based on the Ilastik Pixel Classification Workflow (random forest classifier)^42^, as previously described^27^. For quantification of the white matter structures two representative sections per brain were analyzed per group (n = 4 mice per treatment group). Cell quantification was performed using a semi-automated, custom Fiji/ImageJ macro-based workflow. Images were manually thresholded to generate binary masks, followed by particle analysis using predefined measurement criteria individualized to each cell type. The resulting cell counts from the two analyzed sections were averaged for each brain and used for subsequent statistical analysis.

### Histology and immunofluorescence

Conventional histology or immunofluorescence staining were performed using standard protocols on cryosections. Primary antibody and secondary antibodies are listed in **Suppl. Table 4**. Slides were coverslipped using Vectashield mounting medium supplemented with DAPI.

### Quantification of immunofluorescence images

Defined tumor regions were imaged using a Zeiss LSM 980 Airyscan 2 confocal microscope and exported as .czi files. Images were analyzed in Fiji/ImageJ using a semi-automated, custom macro-based workflow for fluorescence quantification. The workflow included Gaussian blurring for noise reduction, manual thresholding, and watershed segmentation to identify individual objects in the resulting binary images. Objects were then quantified according to predefined size and intensity criteria. For each sample, four fields of view (424.27 x 424.27 µm each) were analyzed, and the resulting measurements were averaged for statistical evaluation.

### SeqIF imaging (Lunaphore COMET platform)

The SeqIF antibody panel included previously validated antibodies as well as newly selected antibodies (**Suppl. Table 5**). The panel was applied to tissue sections using the COMET platform. For SeqIF analysis, 10 μm cryosections were generated from tissue samples and mounted onto Epredia SuperFrost Ultra Plus GOLD adhesion slides (Thermo Fisher Scientific). Tissue preparation was then performed as previously described^43^.

### Statistical analysis

For statistical analyses GraphPad Prism (v10.1.2 for Windows, GraphPad Software) was used. Individual data points are shown together with the mean ± standard error of the mean (SEM). The number of biological replicates (n) and statistical tests applied are specified in the respective figure legends. Group comparisons were carried out using a two-tailed unpaired t-test. For correlation studies a simple linear regression test was used, and the coefficient of determination (R²) is reported. Kaplan-Meier curves were tested with log-rank-test. A p-value below 0.05 was considered statistically significant.

## Results

### CDNP-R848 therapy response across glioma models is heterogeneous

We have previously established that a cyclodextrin nanoparticle formulation encapsulating the TLR7 agonist R848 (CDNP-R848) leads to sustained tumor regression and increased survival in the hypermutated Gl261 glioma model. Therefore, we set out to investigate the generalizability of CDNP-R848 efficacy and asked whether CDNP-R848 has therapeutic efficacy across a broader spectrum of immunocompetent glioma models. Following engraftment of Gl261, SB28, 005 or CT2A glioma cells, CDNP-R848 treatment was intravenously administered following baseline MRI (MRI1). Tumor growth was monitored weekly by longitudinal MRI (MRI 2 and 3) and response or resistance was classified according to modified iRANO criteria^12,13,17,18^ (**Fig. 1a**). Untreated tumors reflected model-specific imaging phenotypes across the four models, characterized by different degrees of intratumoral heterogeneity, flow voids suggesting hypervascularity and edema formation (**Fig. 1b**). To our surprised upon treatment, CDNP-R848 induced tumor regression and prolonged survival only in the Gl261 model (mean tumor volume at MRI 3 in Gl261: CDNP-R848: 4.8 ± 2.9 mm³ vs. untreated: 51.2 ± 6.8 mm³, *p* < 0.0001; MRI 2: CDNP-R848: 6.1 ± 1.5 mm³ vs. untreated: 15.5 ± 2.6 mm³, *p* = 0.0078; **Fig. 1c; Suppl. Fig. 1**)^12,13^. This treatment effect was in stark contrast to the previously described “moderately immunogenic” 005^19^ and “cold” SB28^20^ and CT2A^21,22–25^ models which all displayed rapid tumor progression despite CDNP-R848 treatment. In line with this aggressive phenotype, SB28 showed aggressive tumor progression despite treatment without tumor burden reduction nor survival benefit (mean tumor volume MRI 3 in SB28: CDNP-R848 55.3 ± 7.2 mm³ vs. untreated 39.8 ± 11.1 mm³, *p* = 0.2876; MRI 2: CDNP-R848 19.0 ± 2.6 mm³ vs. untreated 23.6 ± 6.8 mm³, *p* = 0.4471; **Fig. 1d; Suppl. Fig. 1**). Progressive disease and failure to extend survival was also observed in CT2A and 005 (mean tumor volume MRI 3 in CT2A CDNP-R848: 118.1 ± 6.0 mm³ vs. untreated: 93.1 ± 8.5 mm³, *p* = 0.0732; MRI 2: 27.4 ± 3.9 mm³ vs. 15.5 ± 1.8 mm³, *p* = 0.0069; **Fig. 1e; Suppl. Fig. 1**; mean tumor volume MRI 3 in 005: 28.7 ± 6.4 mm³ vs. 24.8 ± 10.6 mm³, *p* = 0.77; MRI 2: CDNP-R848: 15.7.4 ± 3.3 mm³ vs. untreated: 10.3 ± 4.4 mm³, *p* = 0.37; **Fig. 1f; Suppl. Fig. 1,2**). In the responsive Gl261 model, CDNP-R848-treated animals reached a median survival of 64 days markedly exceeding the median survival of untreated Gl261-bearing mice reported previously by our group (64 vs 32 days, Turco et al). In the resistant SB28 and CT2A model, CDNP-R848 treatment did not lead to a survival benefit (SB28: 20 vs. 16 days, CT2A: 21 vs. 22.5 days, p>0.05). Collectively, these data demonstrate that CDNP-R848 elicits robust antitumor activity in the Gl261 model but fails to overcome the immunosuppressive barriers present in the 005, CT2A and SB28 models, underscoring the need to define the immunological basis that distinguish therapy response and resistance. Hence, we established a 3D-2D imaging platform to characterize the spatial architecture of the TME across models.

**Figure 1:**
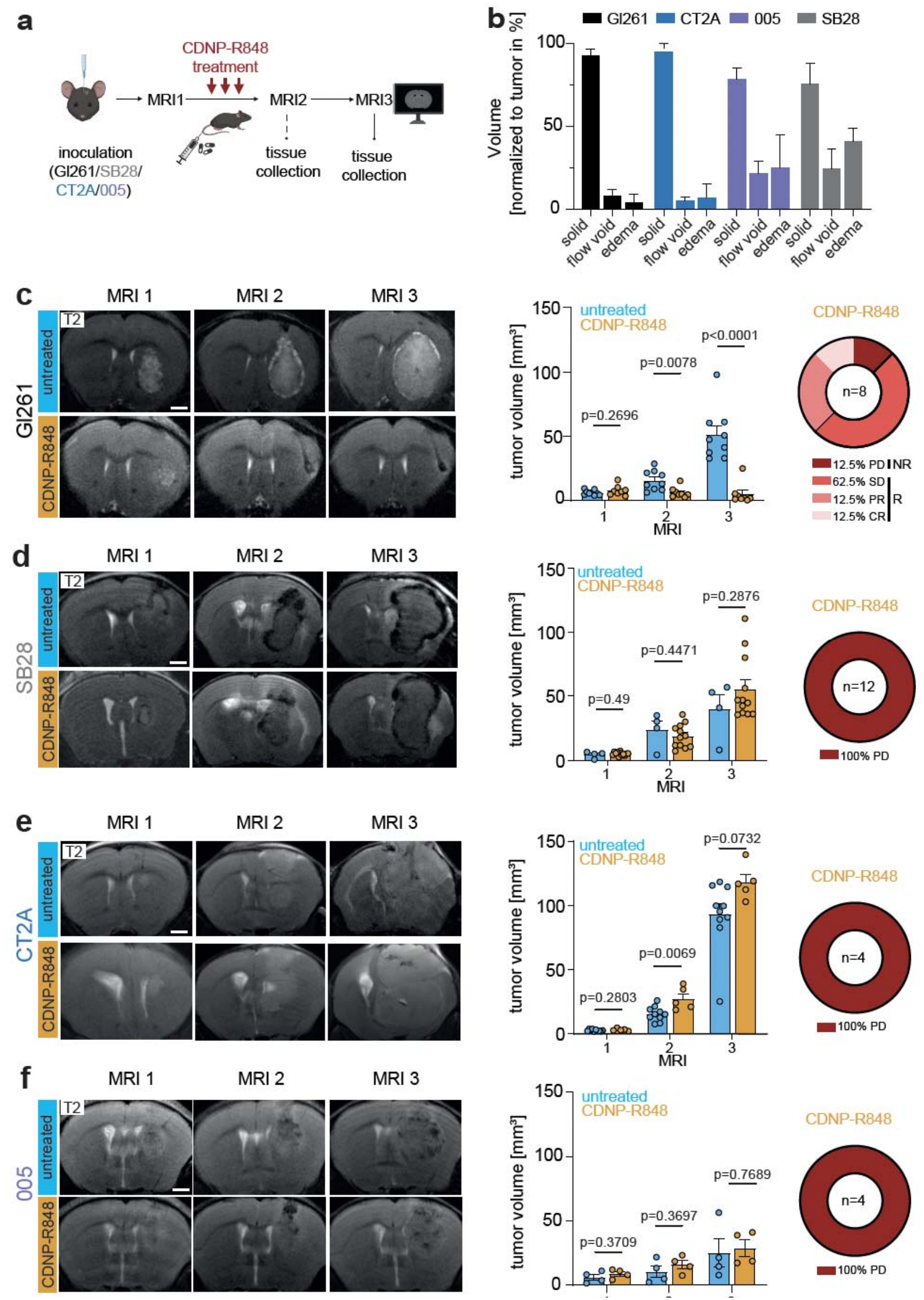
Model dependent efficacy of CDNP-R848 across Gl261, SB28, CT2A, and 005 glioma model. **(a)** Schematic display of the experimental setup. **(b)** Volumes of flow void, edema, and tumor regions, normalized to total tumor volume (%), across the different tumor models. **(c, d, e, f)** <u>Left</u>: Representative T2-weighted MR images of untreated and CDNP-R848-treated animals in the Gl261 (untreated, n = 9; CDNP-R848, n = 8), SB28 (untreated, n = 12; CDNP-R848, n = 4), CT2A (untreated, n = 8; CDNP-R848, n = 4), and 005 (untreated, n = 4; CDNP-R848, n = 4) glioma models at three longitudinal time points (MRI1–MRI3). Scale bar, 1 mm. <u>Middle</u>: Tumor volume quantification per treatment group over the course of CDNP-R848 therapy in Gl261 **(c)**, SB28 **(d)**, CT2A **(e)**, and 005 **(f)** tumor models. <u>Right</u>: Overall response rates in CDNP-R848-treated animals shown as pie charts for each tumor model. CR, complete response; PR, partial response; SD, stable disease; PD, progressive disease; R, responder; NR, non-responder; classifications based on modified iRANO criteria. Data are presented as mean + SEM, with individual mice shown as dots. Statistical significance was determined by an unpaired t-test.

### Phenotyping the TME CDNP-R848 immunotherapy across glioma models

To quantitatively assess the spatial architecture of myeloid and T cells across models, we first performed histopathology by hematoxylin and eosin (H&E) staining showing a disrupted but circumscribed tumor architecture across models (**Suppl. Fig. 4**). Alcian blue staining was used to assess the extracellular matrix which revealed increased glycosaminoglycan deposition in Gl261 tumors compared to CT2A, 005 and SB28, consistent with pronounced stromal remodeling and a more reactive microenvironment in Gl261^26^. We next performed immunofluorescence staining to assess the distribution of innate and adaptive immune cell populations using IBA1, a widely used marker for macrophages and microglia and the pan T cell marker CD3 (**Fig. 2b**). Interestingly, analysis of myeloid cell density did not show differences between treated and untreated animals, hinting towards the necessity for more granular myeloid phenotyping and the assessment of functional markers (IBA1 density: Gl261, untreated: 2640 ± 913 mm^2^ vs. CDNP-R848: 3760 ± 613, ns.; SB28, untreated: 2553 ± 285 vs. CDNP-R848: 3110 ± 188, ns.; CT2A, untreated: 2451 ± 175 vs. CDNP-R848: 2251 ± 394, ns.; 005, untreated: 2914 ± 184 vs. CDNP-R848: 4260 ± 442, ns.; **Fig. 2c**). In contrast, there were pronounced differences in CD3 T cell density between the models, highlighting the importance of adaptive immunity during CDNP-R848 therapy (CD3^+^ density: Gl261, untreated: 308 ± 33 mm^2^ vs. CDNP-R848: 1344 ± 95, *p* = 0.0043; SB28, untreated: 139 ± 9 vs. CDNP-R848: 48 ± 19, *p* = 0.0229; CT2A, untreated: 44 ± 24 vs. CDNP-R848: 127 ± 47, n.s.; 005, untreated: 586 ± 27 vs. CDNP-R848: 1020 ± 105, *p* = 0.0458; **Fig. 2d**). In a subsequent analysis, we calculated the T cells / IBA1 ratio which identified the Gl261 model as immunologically “hot”, 005 moderately immunogenic and CT2A and SB28 as “cold” models and highlights that CDNP-R848 induces a pro-inflammatory shift in the Gl261 model, which is absent in the other models (**Fig. 2e**; **Suppl. Fig. 7a,b**). To further characterize the spatial organization of the TME and identify potential immunological niches underlying response and resistance we focused on the most divergent models, Gl261 and SB28 in subsequent experiments and performed tissue clearing and light sheet microscopy to map immune cell distributions in the entire brain.

**Figure 2:**
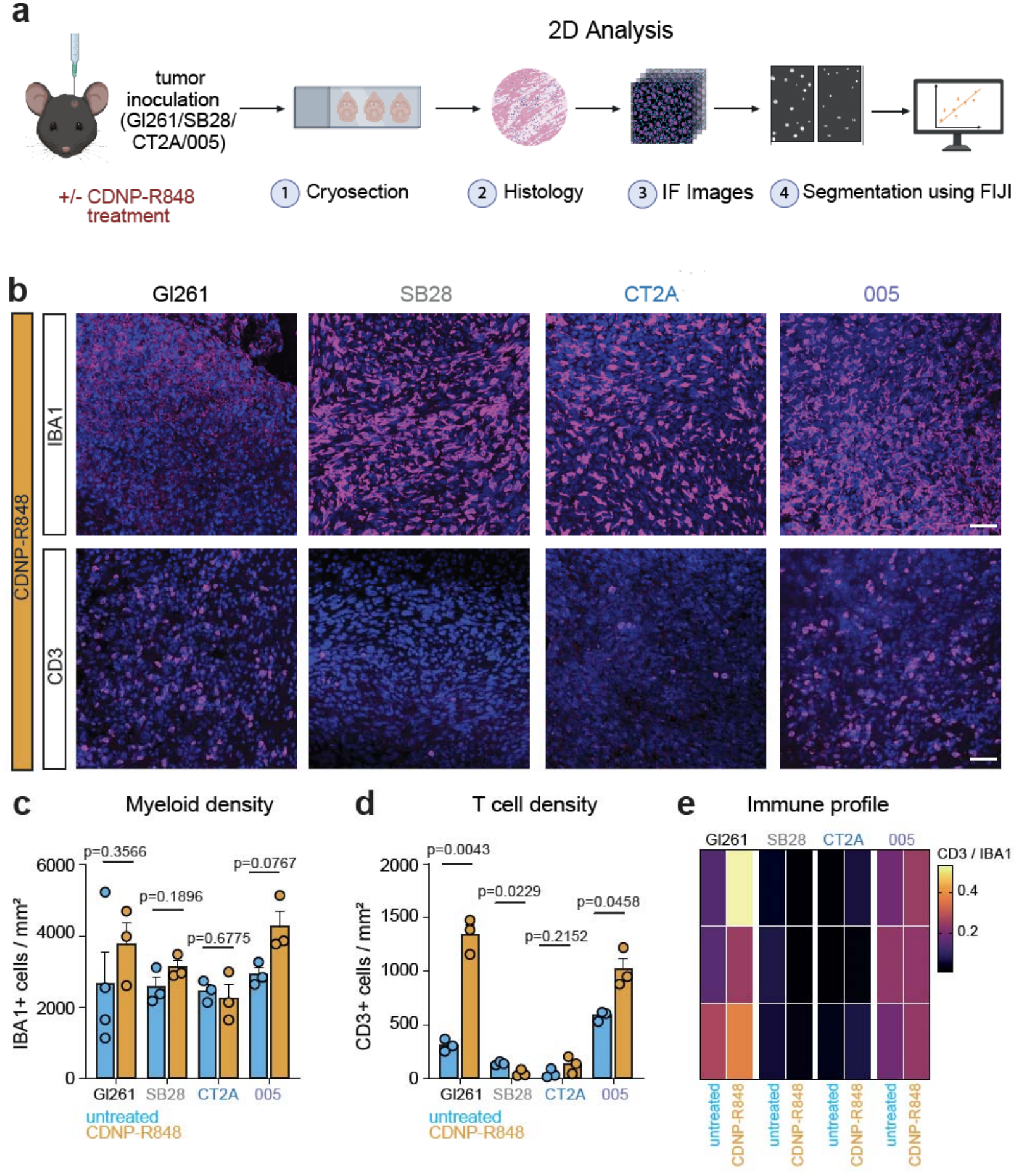
TAM and T cell abundance and architecture differ across glioma models. **(a)** Schematic display of workflow for 2D histological analysis. **(b)** Representative IF images of IBA1^+^ myeloid cells and CD3^+^ T cells (magenta) with DAPI (blue) in CDNP-R848-treated tumors across Gl261, SB28, CT2A, and 005 models. Scale bar: 50 µm. **(c, d)** Quantification of IBA1 **(c)** and CD3^+^ **(d)** cell density for CDNP-R848 treated vs untreated tumors across models. **(e)** Immune profile displayed as heatmap of CD3/IBA1 ratio across tumor models and treatment groups. Gl261, SB28, CT2A, 005 (untreated, n = 3; CDNP-R848, n = 3). Statistical significance was determined by an unpaired t test.

### Whole-brain light-sheet microscopy in conjunction with machine learning identifies spatiotemporal intratumoral immune cell dynamics

To spatially characterize the TME during CDNP-R848 immunotherapy, we developed a 3D imaging pipeline enabling whole-brain mapping of immune cell infiltration at single-cell resolution using tissue clearing and light-sheet microscopy. This resolved the spatial architecture of the antitumor immune response and visualized immunological niches and immune cell recruitment pathways in the entire brain. Immune cells were quantified across multiple regions (intratumoral, peritumoral, major white matter tracts including corpus callosum and alveus, meninges, choroid plexus). Segmentation was performed by ilastik^27^, followed by co-registration of LSM data with a Slicer-generated tumor mask (**Fig. 3a-c**) or by a semi-automated workflow based on a custom Fiji/ImageJ macro for additional regions including the peritumoral area, white matter tracts (corpus callosum, alveus) and midbrain (meninges). Quantitative analysis revealed that untreated Gl261 tumors exhibited a trend towards higher myeloid densities (mean cell density IBA1^+^: CDNP-R848: 39633 ± 6904 [IBA1/mm³] vs. untreated 54841 ± 4495 [IBA1/mm³], *p* = 0.0929); **Fig. 3d, Suppl. Fig. 8b)**. While absolute counts of CD3⁺ T cells and T cell densities were slightly higher in untreated tumor (CD3^+^ cell count: CDNP-R848: 86071 ± 40295 vs. untreated 570744 ± 142080, *p* = 0.0035; **Suppl. Fig. 8b;** mean CD3^+^ density: CDNP-R848 3534 ± 955 [CD3/mm³] vs. untreated 4191 ± 986 [CD3/mm³], *p* = 0.6397; **Fig. 3d)**. Correlation analysis further corroborated that IBA1⁺ cell accumulation was associated with tumor volume during both untreated and treatment conditions (untreated: R^2^ = 0.85, *p* = 0.0011 vs. CDNP-R848, R^2^ = 0.96, *p* < 0.0001; **Suppl. Fig. 8b**). In contrast, CD3⁺ T cells did not correlate with tumor size in CDNP-R848-treated animals (untreated: R^2^ = 0.71, *p* = 0.39 vs CDNP-R848: R^2^ = 0.93, *p* = 0.37; **Suppl**. **Fig. 8b**)^28^. These findings indicate that the extent of intratumoral myeloid infiltration alone does not determine therapeutic efficacy, but rather functional differences of immune cell subsets that govern response and resistance.

**Figure 3:**
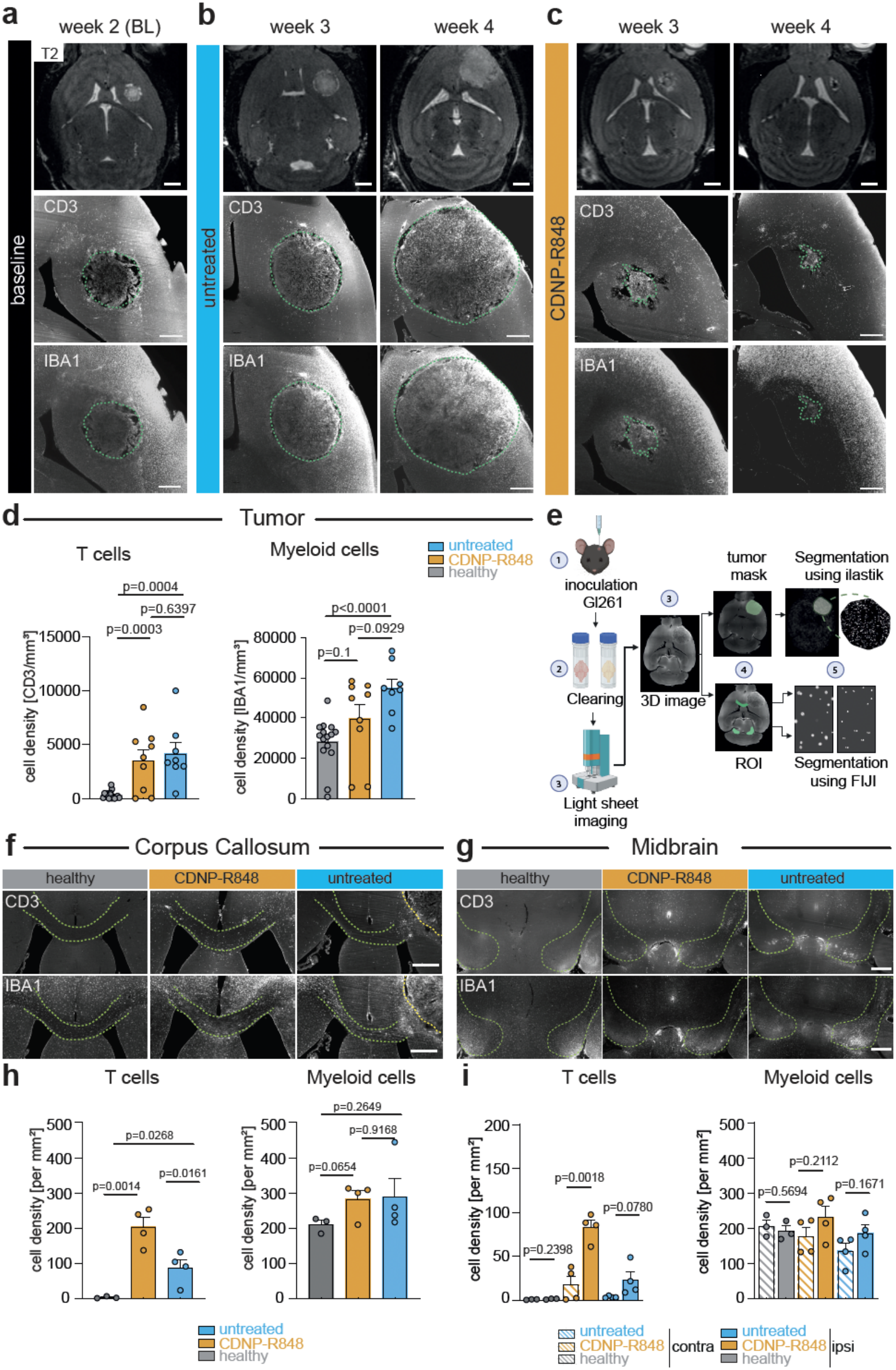
Light-sheet microscopy reveals CDNP-R848-induced immune cell infiltration in tumor and adjacent brain regions in Gl261. **(a, b, c)** Representative T2-weighted MR and CD3/IBA1 immunofluorescence images at **(a)** baseline week 2, **(b)**untreated tumors at weeks 3 and 4, and **(c)** CDNP-R848-treated tumors at weeks 3 and 4. Dashed lines outline tumor regions. MRI scale bar, 1mm; LSM scale bar, 500 µm. **(d)** Quantification of tumor T cell (CD3^+^) and myeloid cell (IBA1^+^) density in healthy vs. untreated and CDNP-R848-treated tumors (untreated, n = 9; CDNP-R848, n = 9). **(e)** Workflow for 3D light-sheet analysis for tumor and tumor adjacent regions using Ilastik and FIJI. **(f, g)** Representative CD3 and IBA1 images of the corpus callosum **(f)** and midbrain **(g)** in healthy, CDNP-R848-treated, and untreated mice. Dashed lines outline the region of interest. Scale bar, 500 µm. **(h)** Quantification of T cell and myeloid cell density in the corpus callosum across groups. (untreated, n = 4; CDNP-R848, n = 4) **(i)** Quantification of T cell and myeloid cell density in the midbrain, separated by contralateral (contra) and ipsilateral (ipsi) hemisphere (untreated, n = 4; CDNP-R848, n = 4). Data are presented as mean + SEM with individual mice shown as dots. Statistical significance was determined by an unpaired t test.

### Immune cell infiltration occurs in immunological niches beyond the tumor core

Whole brain tissue clearing and LSM offer the opportunity to assess immunological niches beyond the tumor core (**Fig. 3e-i**). We therefore performed region specific analysis over multiple brain regions. Here, we observed immune cell accumulation along peritumoral regions and adjacent white matter tracts. Notably, in untreated tumors, myeloid cells accumulate prominently along white matter tracts such as corpus callosum, and alveus suggesting that these structures may serve as migratory routes for TAMs (**Fig. 3f-i**). In contrast, CDNP-R848 increased T cell presence in the corpus callosum and ipsilateral midbrain and meningeal sites (CC mean cell density CD3^+^ per mm³: CDNP-R848 204 ± 26.6 vs. untreated 86.9 ± 23, *p* = 0.0161; **Fig. 3h**; ipsilateral midbrain mean cell density CD3^+^ per mm³: CDNP-R848 83 ± 7.8 vs. untreated 22.7 ± 9, *p* = 0.0024; **Suppl. 8e**). Additionally, CDNP-R848-induced the upregulation of IBA1⁺ signal intensity suggesting activation of myeloid populations, as previously described^29^. Taken together, these results indicate that tumor progression and therapeutic intervention drive expansion and redistribution of myeloid and T cells beyond the tumor core reshaping immune cell trafficking across the brain (**Fig. 3f-i**., **Suppl. Fig. 8d-e**).

### CDNP-R848 remodels immune cell compartments in the Gl261 but fails in the SB28 model

For more granular immune cell phenotyping, we next performed multiplexed immunofluorescence microscopy using the spatial sequential immunofluorescence platform (COMET Lunaphore). Our panel included 13 immune cell markers (**Suppl. Fig. 11, 12, Suppl. Table 5-7**) and enabled in-depth quantification across four predefined regions: tumor core, peritumoral region, corpus callosum, and alveus (**Fig. 4a, b**). To dissect treatment-induced remodeling, we first compared treated and untreated tumors within each model before comparing Gl261 and SB28 directly. Strikingly, T cells were almost absent in SB28 tumors irrespective of treatment status (**Fig. 4d**). In contrast, CDNP-R848 treatment in Gl261, increased CD3^+^ T cell infiltration in both the tumor core and peritumoral region with strongest differences in the corpus callosum and alveus (CC: *p* = 0.027, alveus: *p* = 0.027; **Fig. 4d**). A comparable divergence was evident in the monocyte/macrophage compartment (**Fig. 4c**). CDNP-R848 treatment increased CD68^+^/CCR2^+^ monocyte/macrophage density in Gl261 tumors, with a significant increase in the peritumoral region and a similar trend in the corpus callosum. SB28, in contrast, showed no shift in overall monocyte/macrophage density, irrespective of treatment. To resolve the myeloid response further, we examined CD206 and CCR2 co-expression within the monocyte/macrophage compartment and calculated the differences between treated and untreated groups (Δ = therapy – untreated, **Fig. 4e**). SB28 showed a strong increase of CD206^+^ myeloid cells in both tumor and peritumoral regions, indicating an increase in M2-like macrophages in this resistant model.

**Figure 4:**
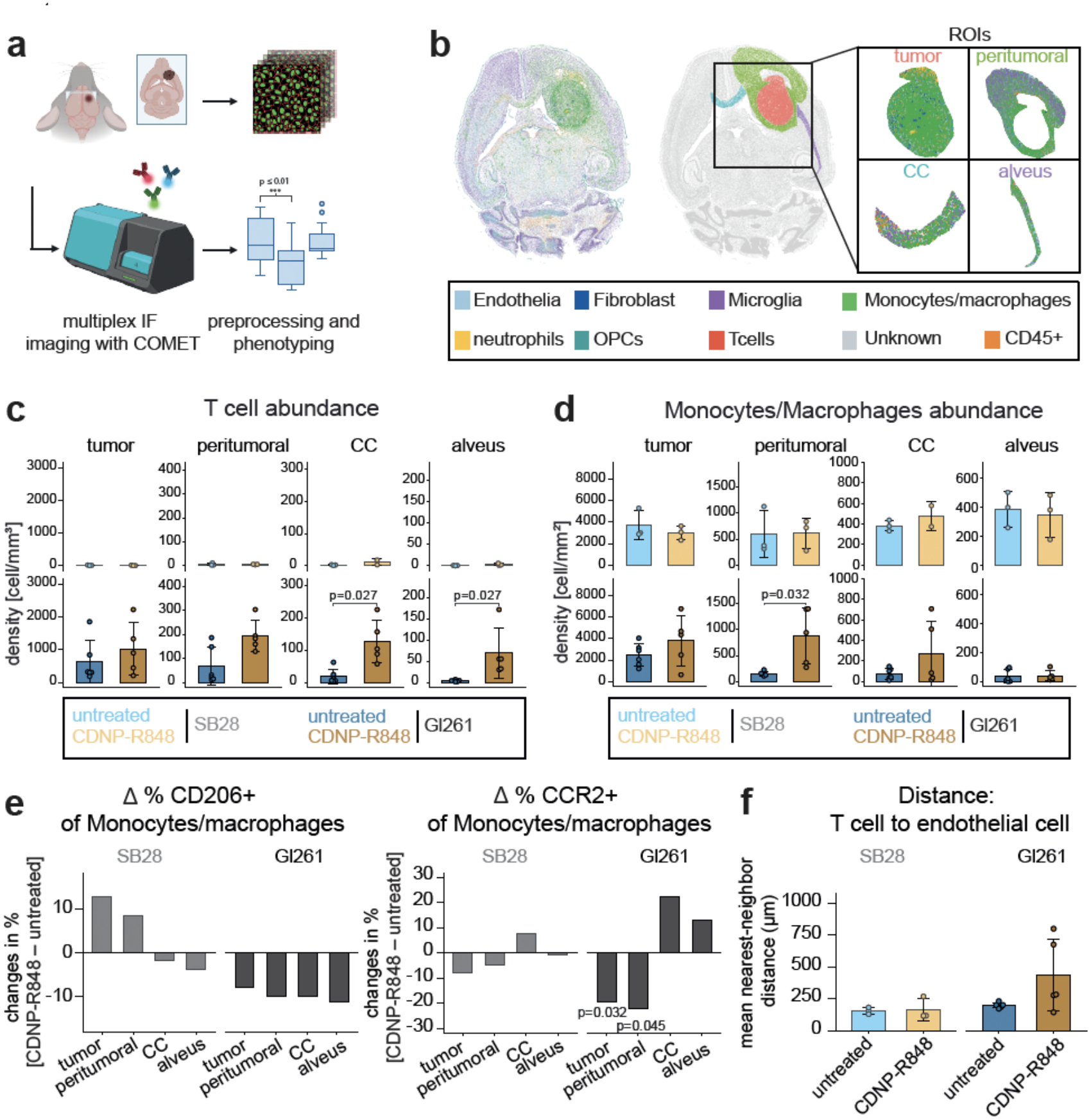
Multiplexed immunofluorescence imaging identifies region-specific and model-specific immune cell architectures. **(a)** Workflow for SeqIF imaging (COMET Lunaphore) **(b)** Representative multiplex image with cell-type classification (left) and definition of regions of interest (ROIs; right): tumor, peritumoral, corpus callosum (CC), and alveus. Color key indicates cell types identified by the following markers: Endothelial cells (CD31^+^), fibroblasts (POSTN^+^), microglia (TMEM119^+^), monocytes/macrophages (CD68^+^/CCR2^+^), T cells (CD3^+^/CD4^+^/CD8^+^), neutrophils (MPO^+^), OPCs (PDGFRA^+^), CD45⁺ cells, and unknown cells. **(c,d)** Cell density for **(c)** T cells (CD3^+^/CD4^+^/CD8^+^) and **(d)** Monocytes/Macrophages ( CD68^+^/CCR2^+^) in tumor, peritumoral, CC, and alveus ROIs in SB28 (top) and Gl261 (bottom) tumors, untreated vs. CDNP-R848. **(e)** Change in the percentage of CD206^+^ (left) and CCR2^+^ (right) monocytes/macrophages with CDNP-R848 treatment relative to untreated for each ROI in SB28 and Gl261 tumors. **(f)** Mean nearest-neighbor distance shows spatial proximity between T cells and endothelial cells in Gl261 (untreated, n = 6; CDNP-R848, n = 5), and SB28 (untreated, n = 3; CDNP-R848, n = 3) tumors, calculated in Python using Squidpy’s *var_by_distance* function. Data are presented as mean ± SD with individual brain shown as dots. Statistical significance was assessed by two-sided Wilcoxon rank-sum tests. For comparisons across the four regions of interest (tumor, peritumoral, corpus callosum, and alveus), P values were adjusted for multiple testing using the Benjamini-Hochberg procedure.

In contrast Gl261 showed a strong decrease of the CD206^+^ macrophages population, consistent with a therapy-driven shift toward an M1-like myeloid phenotype. This divergence between models points to distinct myeloid reprogramming trajectories, likekly underlying therapeutic response and resistance. Using neighborhood analysis, we further found that the distance between T cells and CD31⁺ endothelial cells was increased after CDNP-R848 treatment (**Fig. 4f**) only in the Gl261 model, indicating that T cells infiltrate deeper into the tumor stroma during successful treatmet.

### Spatial immune composition distinguishes the SB28 from the Gl261 model

Direct comparison of treated and untreated mice in Gl261 and SB28 revealed a marked increase in monocyte density within the peritumoral area and adjacent white matter tracts, including the corpus callosum and alveus in SB28 relative to Gl261 (**Fig. 5a**). This pattern is consistent with myeloid accumulation as identified by 3D light-sheet microscopy (**Suppl. Fig. 9**) and spatially coincides with the strong edema in the SB28 model as identified by MRI (**Fig. 1b**). Notably, SB28 grows circumscribed and there were no tumor cells in these white matter structures present.

**Figure 5:**
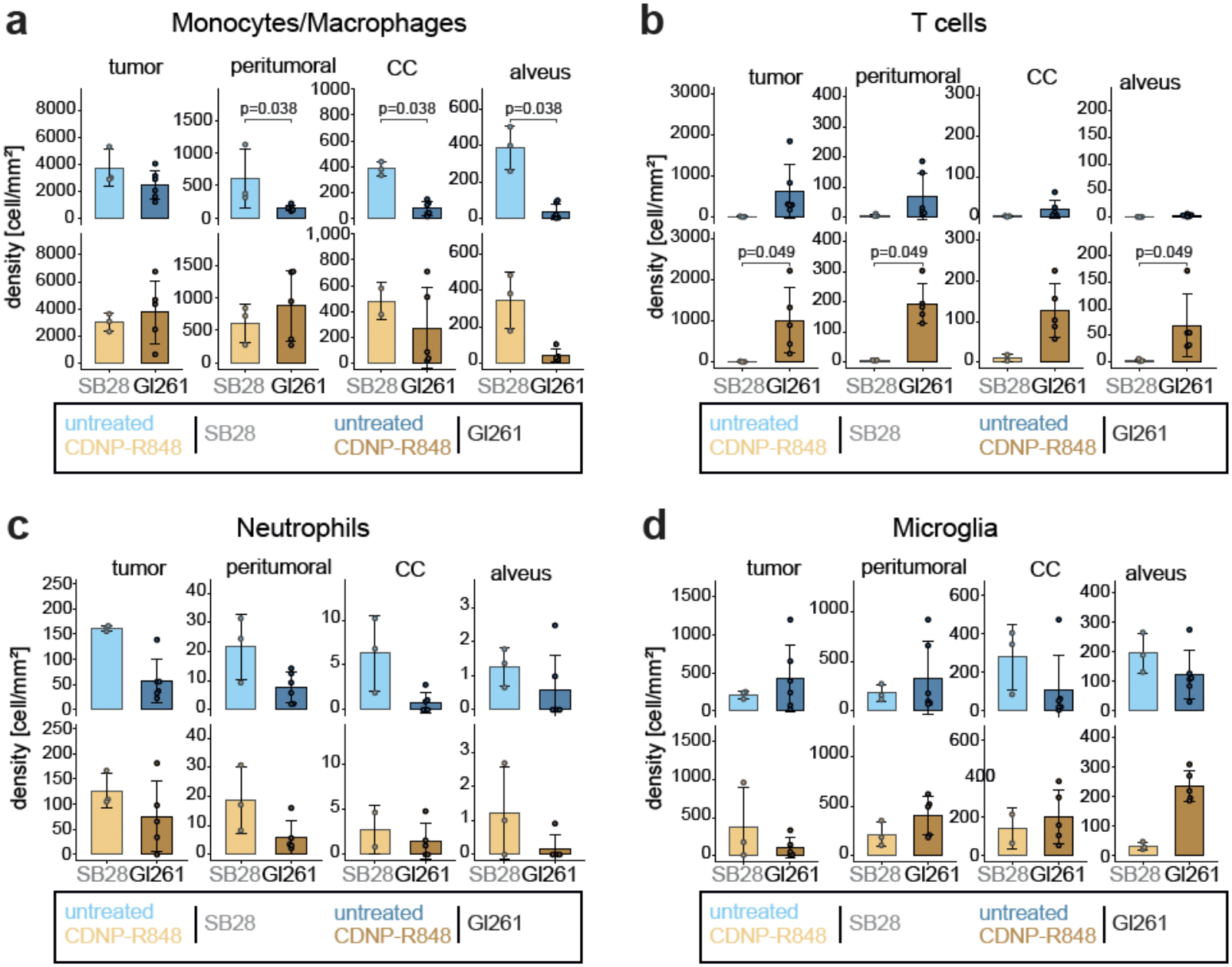
Spatially resolved model-specific cell composition across tumor and peritumoral regions Cell density for **(a)** Monocyte/macrophage (CD68^+^/CCR2^+^), **(b)** T cells (CD3^+^/CD4^+^/CD8^+^), **(c)** Neutrophils (MPO^+^), and **(d)** Microglia (Tmem119^+^) in tumor, peritumoral, CC, and alveus ROIs, comparing SB28 and Gl261 tumors in untreated (top) and CDNP-R848-treated (bottom) mice. Gl261 (untreated, n = 6; CDNP-R848, n = 5), SB28 (untreated, n = 3; CDNP-R848, n = 3). Data are presented as mean ± SD with individual brain shown as dots. Statistical significance was assessed by two-sided Wilcoxon rank-sum tests. For comparisons across the four regions of interest (tumor, peritumoral, corpus callosum, and alveus), P values were adjusted for multiple testing using the Benjamini-Hochberg procedure.

Next, we extended our analysis to additional myeloid populations, including MPO^+^, tumor associated neutrophils which showed a trend toward higher densities in SB28 compared to Gl261 (**Fig. 5b**), whereas microglia showed no significant difference between the two models based on TMEM 119 expression (**Fig. 5d**), indicating that blood-borne macrophages, rather than resident microglia, drive the myeloid response distinguishing the two models.

Together, these findings suggest that resistance in SB28 is associated with spatially restricted immune localization, a myeloid-dominated white matter response, and limited T cell recruitment, whereas Gl261 has a more permissive environment for immune infiltration.

### Adaptive immunity is required for CDNP-R848 mediated tumor control

Our 3D-2D workflow revealed changes in the myeloid niche and especially in the T cell compartment. We therefore set out to verify the dependence on T cells for CDNP-R848-mediated tumor cell killing activity *in vitro* using a multi-cell co-culture assay. Here, Ds red-expressing Gl261 cells, bone marrow-derived macrophages (BMDMs), and primary T cells were longitudinally cocultured and analyzed for tumor cell killing activity using the IncuCyte live cell imager. We observed a strong increase of Caspase 3/7-mediated tumor cell apoptosis after 24h of treatment solely in the presence of both myeloid and T cells upon R848 treatment (Gl261-apoptosis index: Gl261+BMDMs+Tcells vs Gl261+BMDMs, *p = 0.0025,* **Fig. 6b-c),** while BMDMs alone did not induce tumor cell apoptosis and tumor cells alone were unaffected by R848 treatment (mean apoptosis index [norm. to untreated ctrl]: BMDMs 3.1 vs Gl261 1.4, *p* = 0.1124; **Suppl. Fig. 13).** To further dissect the role of adaptive immunity during CDNP-R848 treatment, Gl261 cells were implanted into *Rag2*-deficient mice^30^, which lack functional T and B cells. As expected, Gl261 tumors grew faster in *Rag2*⁻/⁻ mice and exhibited poorer survival compared to wildtype mice (**Fig. 6d-f; Suppl. Fig. 14**). Furthermore, CDNP-R848 efficacy was completely abrogated in *Rag2*⁻/⁻ mice (mean tumor volume at MRI 2: CDNP-R848 53.1 ± 7.4 mm³ vs. untreated 51.1 ± 6.7 mm³, *p* = 0.8463; **Fig. 6e**. Anti-CD3 staining validated the absence of T cells in *Rag2*⁻/⁻ mice, compared to the abundant T cell infiltration in wildtype mice (**Suppl. Fig. 14b**). These findings demonstrate that, despite macrophage-mediated antitumor activity of CDNP-R848, effective tumor control critically depends on the adaptive immune cell compartment.

**Figure 6:**
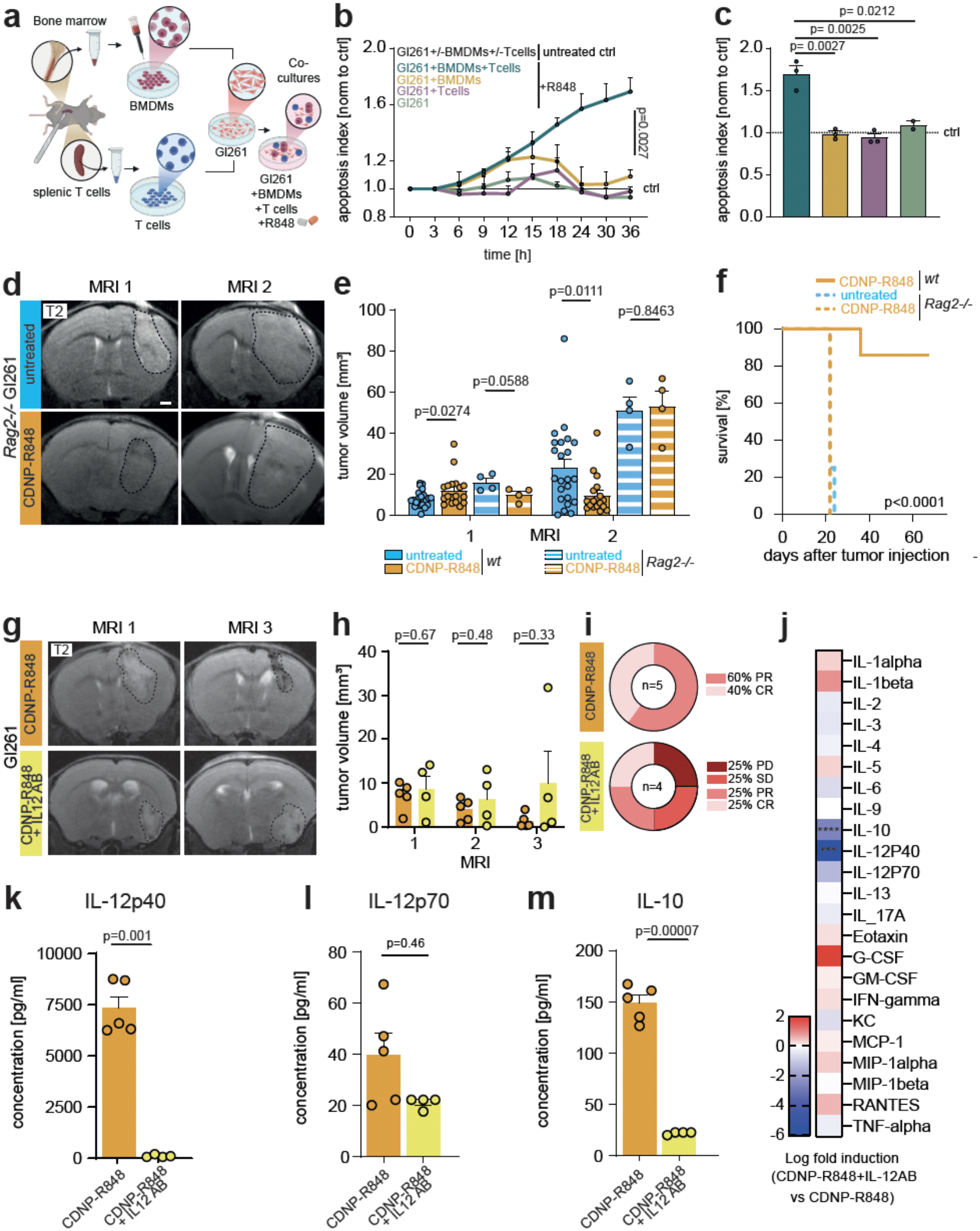
CDNP-R848 efficacy is T cell-dependent and linked to IL-12 signaling **(a)** Schematic of the in vitro co-culture assay. **(b)** Apoptosis index over time (normalized to untreated control) in Gl261 co-cultures with BMDMs and/or T cells, ± R848. **(c)** Apoptosis index at 36h timepoint across co-culture conditions. **(d)** Representative T2-weighted MRI images of *Rag2*^-/-^ Gl261-bearing mice, untreated vs. CDNP-R848-treated. Dashed lines outline tumor. **(e)** Tumor volume in wt and Rag2^-/-^ Gl261-bearing mice, untreated vs. CDNP-R848-treated mice. (*wt* untreated, n = 32; *wt* CDNP-R848, n = 26; *Rag2*⁻/⁻ untreated, n = 4; *Rag2*⁻/⁻ CDNP-R848, n = 4). **(f)** Kaplan–Meier survival curves for wild-type (wt) and Rag2^-/-^ Gl261-bearing mice, untreated and CDNP-R848-treated (*wt* CDNP-R848, n = 5; *Rag2*⁻/⁻ untreated, n = 4; *Rag2*⁻/⁻ CDNP-R848, n = 4). **(g)** Representative T2-weighted MR images of wt Gl261-bearing mice treated with CDNP-R848 alone or CDNP-R848 + IL-12 neutralizing antibody (AB). **(h)**Tumor volume in CDNP-R848-(n = 5) vs. CDNP-R848+IL-12 AB-(n = 4) treated mice. **(i)** Response classification in Gl261-bearing mice treated with CDNP-R848 (n = 5) or CDNP-R848+IL-12 AB (n = 4). CR, complete response; PR, partial response; SD, stable disease; PD, progressive disease; R, responder; NR, non-responder. Data are presented as mean + SEM with individual mice shown as dots. Statistical significance in **b**, **c**, **e** and **h** was determined by unpaired t test. Survival in **f** was analyzed using Kaplan-Meier curves and compared using the log-rank test. **(j)** Heatmap of log2 fold changes of all 23 analytes (CDNP-R848 + IL-12 AB vs. CDNP-R848), calculated as the difference between group means of log2-transformed concentrations. Values below the lower limit of quantification were assigned half of the lowest standard; IL-9 was below the limit of quantification in all samples. Only IL-10 (q < 0.001) and IL-12p40 (q = 0.001) remained significant after correction; all other comparisons were non-significant. **(k)** IL-12p40, **(l)** IL-12p70, and **(m)** IL-10 concentrations in supernatants of tumor-bearing hemispheres of CDNP-R848 (n = 5) vs. CDNP-R848 + IL-12 AB-treated (n = 4) mice, measured by Luminex. Data in **k**, **l** and **m** are presented as mean + SD with individual mice shown as dots. Cytokine concentrations were log2-transformed prior to analysis and compared by unpaired Welch’s t test with correction for multiple testing across all analytes (two-stage step-up procedure of Benjamini, Krieger and Yekutieli, Q = 5%); q values are indicated.

### IL-12 depletion leads to reduced tumor control following CDNP-R848 treatment

We have previously identified IL-12 as the most upregulated cytokine during CDNP-R848 treatment^12,13^. However, its functional relevance has remained incompletely understood. IL-12 has been reported to promote CD4 and cytotoxic T cell immunity, making it a plausible effector arm for CDNP-R848^31^. To probe the mechanism of CDNP-R848 response we performed depletion experiments by intravenous anti IL-12 antibody delivery in CDNP-R848 treated mice (**Fig. 6g**). Depletion of IL-12 was validated by Elisa in supernatants from Gl261 bearing hemispheres (IL-12 conc. CDNP-R848: 6.9 ± 0.7 ng/ml vs. CDNP-R848 + IL-12 AB: 0.3 ± 0.08 ng/ml; *p* = 0.0007; **Suppl**. **Fig. 15b**). Interestingly, IL-12 depletion partially impaired the therapeutic response in mice, illustrating that IL-12 is required for tumor eradication, but is not the sole effector of CDNP-R848 activity (**Fig. 6h,i**). To resolve how IL-12 depletion reshapes the local cytokine milieu, we performed a multiplexed cytokine assay in supernatants from tumor-bearing hemispheres (**Fig. 6j; Suppl. Fig. 15**). Here, IL-12 depletion selectively collapsed the IL-12 axis, reducing IL-12p40 by 62-fold and IL-12p70 to near-background levels (IL-12p40: CDNP-R848: 7324 ± 1285 pg/ml vs. CDNP-R848 + IL-12 AB 119 ± 60 pg/ml, q = 0.001 after FDR correction; **Fig. 6k**; IL-12p70: CDNP-R848: 43 ± 21 pg/ml vs. CDNP-R848 + IL-12 AB 3 ± 7 pg/ml, q = 0.46 after FDR correction; **Fig. 6l**). Notably, IL-10 was the only cytokine beyond the IL-12 subunits that was significantly reduced, falling from 148 ± 17 pg/ml to below detection imit (p < 0.0001; **Fig. 6m**), while 20 of 23 analytes, including TNF-α, IL-6, IL-1β and the myeloid chemokines MCP-1, MIP-1α and MIP-1β, remained unchanged (**Suppl. Fig. 15**). The other downstream effector of IL-12, IFN-γ, was not reduced upon IL-12 depletion, suggesting that residual IL-12-independent IFN-γ sources are insufficient to sustain response. Taken together, these findings position IL-12 as a required, non-redundant effector of CDNP-R848-mediated tumor eradication. Principal component analysis of the cytokine profiles separated both groups along PC2 (26.6% of variance) without overlap, with IL-10 and IL-12p40 dominating the corresponding loadings, whereas PC1 (45.9%) reflected interindividual variation (**Suppl. Fig. 16a, b**). Ranking animals by tumor volume change revealed no gradient of cytokine profiles along the response axis, although the single remarkably progressing animal displayed the highest levels of myeloid inflammatory cytokines IL-1β, IL-5, Eotaxin and MCP-1 across the cohort (**Suppl. Fig. 16d-g**), reminiscent of the myeloid dominated resistance phenotype observed in SB28 and CT2A (**Fig. 5**). Our data indicate that IL-12 blockade acts selectively on the IL-12/IL-10 axis while leaving the broader TLR7/8-driven inflammatory response intact. The concomitant loss of therapeutic efficacy despite an otherwise preserved inflammatory milieu argues that myeloid activation by CDNP-R848 is not sufficient for tumor eradication and requires an intact IL-12 axis.

### R848 induces iNOS activity in human IL-4 differentiated blood-derived macrophages

To assess translatability of our approach to glioma patients, we analyzed R848 specific non-cytostatic concentration ranges using GBM patient-derived stem cell cultures maintained as neurospheres (TSC) and tumor-like organoids (TO). No anti-proliferate effects were detected for either R848 or NP-formulated R848 between 0.03 – 300 µM (**Suppl. Fig. 17a, b**). We therefore assessed the effects of R848 on IL-4 induced, M2-like differentiated macrophages derived from healthy human PBMCs by determining iNOS activity upon R848 exposure. This resulted in a donor-specific pro-inflammatory shift and increased iNOS expression, a main marker of M1-like myeloid polarization (**Suppl. Fig. 17c-e)**. Lastly, we examined patient-derived CD11b^+^ TAMs from GBM patients which were exposed to R848. With TAM tolerance towards R848 starting to decrease between 1.6 – 37 µM (**Suppl. Fig. 17f**), iNOS activity remained weak and very heterogenous across this patient cohort (**Suppl. Fig. 17g**).

These results point towards the peripheral myeloid compartment being pharmacologically reprogrammable along the monocyte differentiation trajectory but progressively lose this capacity during long-term suppression in the TME. Resolving where this targetability is lost and how it can be reverted will be required to determine whether peripheral myeloid modulation could translate into altered TAM phenotypes in brain tumor patients.

## Discussion

Overcoming the profound immunosuppression of glioma remains a major challenge, with most tumors exhibiting limited T cell infiltration and a myeloid dominated TME that restricts the efficacy of immunotherapy^8^. While activation of innate immune pathways has emerged as a promising strategy, the determinants of therapeutic response remain poorly understood^9,10^. Here, we demonstrate that the efficacy of CDNP-R848 is governed not simply by immune cell abundance but by the spatial organization of the TME. By combining whole-brain tissue clearing, multiplexed spatial imaging, and genetic interrogation of adaptive immunity, we identify the immune architecture as an important determinant of response to TLR7/8 activation.

Our previous work established potent antitumor activity of CDNP-R848 in the Gl261 model and identified macrophages as a key effector population^12^. Here, we extend these findings by investigating multiple immunocompetent glioma models with distinct immune phenotypes. Whereas Gl261 responded robustly to treatment, SB28, CT2A and 005 were completely resistant, highlighting the marked heterogeneity of glioma immune landscapes and demonstrating that therapeutic efficacy cannot be easily generalized across models. A major finding of this study is that treatment response is associated with qualitative and spatial remodeling of immune populations rather than their overall abundance.

In contrast to traditional tissue sectioning approaches, three-dimensional whole-brain imaging preserves the tissue architecture which revealed fundamentally distinct TMEs. Responsive Gl261 tumors displayed homogeneous immune infiltration with widespread T cell distribution, whereas resistant SB28 and CT2A tumors formed impenetrable barriers restricting anti-tumoricidal immune cell dynamics and activity. Model-specific immune architectures suggest that spatial immune organization is a critical determinant of therapeutic susceptibility.

Multiplex microscopy further revealed distinct myeloid niches associated with therapeutic response and resistance. While Gl261 showed treatment associated myeloid remodeling and fewer CD206^+^ myeloid derived suppressor cells (MDSCs), SB28 exhibited pronounced accumulation of MDSCs in peritumoral areas, corpus callosum and alveus. Thus, the “cold” TME was not characterized by a lack of immune cells per se, but rather by their spatial restriction and an unfavorable myeloid composition, suggesting that the organization and functional state of immune niches may be critical determinants of therapeutic responsiveness. To overcome resistance we propose the combination of synergistic therapies as previously illustrated by us and others^13^. We envision that CDNP-R848 would act synergistically with adoptive T cell therapies including CAR-T cell therapies, given the strong induction of IL-12 and other cytokines driving T effector cell responses. The potent induction of T cell function upon IL-12 stimulation has also been proposed by others in the context of cell therapy or in combination with checkpoint inhibition^33–36^. The IL-12 neutralization experiment suggests that IL-12 contributes to, but is not the only mediator of CDNP-R848 efficacy. The concomitant loss of IL-10 is consistent with IL-10 acting as a feedback loop of the IL-12-driven Th1 response rather than as an independent suppressive axis, as IL-12-induced STAT4 signaling drives IL-10 co-expression in Th1 and NK cells to self-limit inflammatory pathology^36^. Importantly, removal of this suppressive arm did not improve but rather impaired tumor control, arguing that IL-10-mediated suppression is not rate-limiting for CDNP-R848 efficacy in this model.

Our previous study concluded that the antitumor effect of CDNP-R848 is largely mediated by macrophages, as depletion of either CD4⁺ or CD8⁺ T cells individually did not abrogate treatment efficacy^12^. However complete genetic depletion of adaptive immunity in *Rag2*⁻/⁻ mice, abolishes treatment effect, hinting at compensatory mechanisms when only single populations are depleted.

Our study has several limitations: Although whole-brain tissue clearing provides comprehensive spatial characterization, its restriction to strong epitopes, inability of multiplexing, and complex quantification currently limits throughput. Furthermore, *Rag2^-/-^* deficient mice demonstrate the requirement for adaptive immunity, but do not distinguish between the relative contributions of CD4^+^, CD8^+^ or B cell responses for treatment efficacy. Also, the functional role of IL-12 and whether IL-12 is not only necessary but also sufficient to induce response, as suggested by IL-12 monotherapy approaches in preclinical and clinical studies^37,38^, will require future studies.

In summary, we leverage an imaging platform that enables the systematic evaluation of response and resistance to CDNP-R848 immunotherapy across 4 immuno-competent glioma models in which we showcase crucial steps necessary to induce anti-tumor immunity.

## Acknowledgements

The authors acknowledge technical support by Rosa Eurich and support from the Light Microscopy Core Facility (Dr. Damir Krunic, Manuela Brom). We thank Lisa Künstler and Esther Kimmle for their technical assistance with COMET (Lunaphore) multiplex imaging experiments. The authors further thank Seyedamin Razavizadeh (UMM) for technical assistance with the Blaze platform.

## Author contributions

B.B., J. G. S., I.W. and M.O.B. designed the experiments and conceptualized the study. B.B., J. G. S., M.F., K.K.J, R.S. and I.W. performed *in vivo* experiments and analyzed data. R.J. and I.W. performed in vitro analysis. B.B., J. G. S., M.F., D.Schw., S.H., M.B and M.O.B. performed MRI experiments and data analysis. B.B. J.G.S., and G.J.B. performed light-sheet microscopy. D.A.A., S.M., F.C., F.A. S.J., C.P, C.S., T.B., L.B, V.V., I.P., W.W., M.P. and A.A. provided analytical tools and resources. A.W. and C.H.M. performed organoid experiments. A.R.O., N.E. and C.B.R. synthesized and characterized CDNP-R848. D.Scha. supervised J.A.E., L.H. and V.P. for COMET experiments and data analysis. B.B., J. G. S., I.W. and M.O.B. wrote the manuscript with input from all co-authors.

## Conflict of interest reporting

D.Scha. reports funding from GSK and received fees/honoraria from Alpenglow, ariadne.ai, GSK, Immunai, Lunaphore, and Noetik. The other authors declare no conflict of interest in regard to this manuscript.

## Data availability

The raw data for charts and graphs are available for Figs. 1-6 and Supplementary Figs. 1-6 in the source data file. Additional data is available from the corresponding author upon reasonable request. Source data are provided with this paper.

## References

1. Binnewies, M. et al. Understanding the tumor immune microenvironment (TIME) for effective therapy. Nat. Med. 24, 541–550 (2018).

2. Freeburg, N. F. et al. The critical role of the endogenous immune compartment after CAR T cell therapy in recurrent GBM. Cell 0, (2026).

3. Choi, B. D. et al. Intraventricular CARv3-TEAM-E T Cells in Recurrent Glioblastoma. N. Engl. J. Med. 390, 1290–1298 (2024).

4. Platten, M. et al. A vaccine targeting mutant IDH1 in newly diagnosed glioma. Nature 592, 463–468 (2021).

5. Bunse, L., Bunse, T., Kilian, M., Quintana, F. J. & Platten, M. The immunology of brain tumors. Sci. Immunol. 10, eads0449 (2025).

6. Mahdi, J., Trivedi, V. & Monje, M. The promise of immunotherapy for central nervous system tumours. Nat. Rev. Immunol. 26, 213–229 (2026).

7. Omuro, A. et al. Radiotherapy combined with nivolumab or temozolomide for newly diagnosed glioblastoma with unmethylated MGMT promoter: An international randomized phase III trial. Neuro-Oncol. 25, 123–134 (2023).

8. Moreno-Sanchez, P. M., Rezaeipour, M., Inderberg, E. M., Platten, M. & Golebiewska, A. Immunosuppressive mechanisms and therapeutic interventions shaping glioblastoma immunity. Nat. Cancer 7, 29–42 (2026).

9. Friebel, E. et al. Single-Cell Mapping of Human Brain Cancer Reveals Tumor-Specific Instruction of Tissue-Invading Leukocytes. Cell 181, 1626–1642.e20 (2020).

10. Miller, T. E. et al. Programs, origins and immunomodulatory functions of myeloid cells in glioma. Nature 640, 1072–1082 (2025).

11. Tarannum, M. et al. Engineering innate immune cells for cancer immunotherapy. Nat. Biotechnol. 43, 516–533 (2025).

12. Turco, V. et al. T cell-independent eradication of experimental glioma by intravenous TLR7/8-agonist-loaded nanoparticles. Nat. Commun. 14, 771 (2023).

13. Scheck, J. G. et al. Multimodality mapping of immunotherapy distribution as a predictive marker in glioma. Neuro-Oncol. 28, 1038–1052 (2026).

14. Renier, N., et al. iDISCO: A Simple, Rapid Method to Immunolabel Large Tissue Samples for Volume Imaging. Cell 159, 896–910 (2014).

15. Rivest, F. et al. Fully automated sequential immunofluorescence (seqIF) for hyperplex spatial proteomics. Sci. Rep. 13, 16994 (2023).

16. Oh, T. et al. Immunocompetent murine models for the study of glioblastoma immunotherapy. J. Transl. Med. 12, 107 (2014).

17. Okada, H. et al. Immunotherapy response assessment in neuro-oncology: a report of the RANO working group. Lancet Oncol. 16, e534–e542 (2015).

18. Aslan, K. et al. Heterogeneity of response to immune checkpoint blockade in hypermutated experimental gliomas. Nat. Commun. 11, 931 (2020).

19. Marumoto, T. et al. Development of a novel mouse glioma model using lentiviral vectors. Nat. Med. 15, 110–116 (2009).

20. Wiesner, S. M. et al. De novo induction of genetically engineered brain tumors in mice using plasmid DNA. Cancer Res. 69, 431–439 (2009).

21. Seyfried, T. N., El-Abbadi, M. & Roy, M. L. Ganglioside distribution in murine neural tumors. Mol. Chem. Neuropathol. 17, 147–167 (1992).

22. Genoud, V. et al. Responsiveness to anti-PD-1 and anti-CTLA-4 immune checkpoint blockade in SB28 and GL261 mouse glioma models. Oncoimmunology 7, e1501137 (2018).

23. Simonds, E. F. et al. Deep immune profiling reveals targetable mechanisms of immune evasion in immune checkpoint inhibitor-refractory glioblastoma. J. Immunother. Cancer 9, (2021).

24. Khan, S. M. et al. Impact of CD4 T cells on intratumoral CD8 T-cell exhaustion and responsiveness to PD-1 blockade therapy in mouse brain tumors. J. Immunother. Cancer 10, e005293 (2022).

25. Chen, D. et al. CTLA-4 blockade induces a microglia-Th1 cell partnership that stimulates microglia phagocytosis and anti-tumor function in glioblastoma. Immunity 56, 2086–2104.e8 (2023).

26. Cox, T. R. The matrix in cancer. Nat. Rev. Cancer 21, 217–238 (2021).

27. Schregel, K. et al. A Cellular Ground Truth to Develop MRI Signatures in Glioma Models by Correlative Light Sheet Microscopy and Atlas-Based Coregistration. J. Neurosci. Off. J. Soc. Neurosci. 43, 5574–5587 (2023).

28. Schalper, K. A. et al. Objective measurement and clinical significance of TILs in non-small cell lung cancer. J. Natl. Cancer Inst. 107, dju435 (2015).

29. Kozlowski, C. & Weimer, R. M. An Automated Method to Quantify Microglia Morphology and Application to Monitor Activation State Longitudinally In Vivo. PLOS ONE 7, e31814 (2012).

30. Hao, Z. & Rajewsky, K. Homeostasis of Peripheral B Cells in the Absence of B Cell Influx from the Bone Marrow. J. Exp. Med. 194, 1151–1164 (2001).

31. Wojno, E. D. T., Hunter, C. A. & Stumhofer, J. S. The Immunobiology of the Interleukin-12 Family: Room for Discovery. Immunity 50, 851–870 (2019).

32. Agliardi, G. et al. Intratumoral IL-12 delivery empowers CAR-T cell immunotherapy in a pre-clinical model of glioblastoma. Nat. Commun. 12, 444 (2021).

33. Landoni, E. et al. IL-12 reprograms CAR-expressing natural killer T cells to long-lived Th1-polarized cells with potent antitumor activity. Nat. Commun. 15, 89 (2024).

34. Saha, D., Martuza, R. L. & Rabkin, S. D. Macrophage Polarization Contributes to Glioblastoma Eradication by Combination Immunovirotherapy and Immune Checkpoint Blockade. Cancer Cell 32, 253–267.e5 (2017).

35. Lugani, S. et al. Dual Immunostimulatory Pathway Agonism through a Synthetic Nanocarrier Triggers Robust Anti-Tumor Immunity in Murine Glioblastoma. Adv. Mater. 35, 2208782 (2023).

36. Saraiva, M. et al. Interleukin-10 production by Th1 cells requires interleukin-12-induced STAT4 transcription factor and ERK MAP kinase activation by high antigen dose. Immunity 31, 209–219 (2009).

37. Barrett, J. A. et al. Regulated intratumoral expression of IL-12 using a RheoSwitch Therapeutic System® (RTS®) gene switch as gene therapy for the treatment of glioma. Cancer Gene Ther. 25, 106–116 (2018).

38. Chiocca, E. A. et al. Regulatable interleukin-12 gene therapy in patients with recurrent high-grade glioma: Results of a phase 1 trial. Sci. Transl. Med. 11, eaaw5680 (2019).

39. Zhang, X., Goncalves, R. & Mosser, D. M. The isolation and characterization of murine macrophages. Curr. Protoc. Immunol. Chapter 14, 14.1.1–14.1.14 (2008).

40. Aslan, K. et al. Heterogeneity of response to immune checkpoint blockade in hypermutated experimental gliomas. Nat. Commun. 11, 931 (2020).

41. Rodell, C. B. et al. TLR7/8-agonist-loaded nanoparticles promote the polarization of tumour-associated macrophages to enhance cancer immunotherapy. Nat. Biomed. Eng. 2, 578–588 (2018).

42. Berg, S. et al. ilastik: interactive machine learning for (bio)image analysis. Nat. Methods 16, 1226–1232 (2019).

43. Wünnemann, F. et al. Spatial multiomics of acute myocardial infarction reveals immune cell infiltration through the endocardium. Nat. Cardiovasc. Res. 4, 1345–1362 (2025).

44. Schapiro, D. et al. MCMICRO: a scalable, modular image-processing pipeline for multiplexed tissue imaging. Nat. Methods 19, 311–315 (2022).

45. Di Tommaso, P. et al. Nextflow enables reproducible computational workflows. Nat.Biotechnol. 35, 316–319 (2017).

46. Greenwald, N. F. et al. Whole-cell segmentation of tissue images with human-level performance using large-scale data annotation and deep learning. Nat. Biotechnol. 40, 555–565 (2022).

47. Nirmal, A. J. & Sorger, P. K. SCIMAP: A Python Toolkit for Integrated Spatial Analysis of Multiplexed Imaging Data. J. Open Source Softw. 9, 6604 (2024).

48. Fritah, S. et al. Temozolomide-Induced RNA Interactome Uncovers Novel LncRNA Regulatory Loops in Glioblastoma. Cancers 12, 2583 (2020).

49. Dirkse, A. et al. Stem cell-associated heterogeneity in Glioblastoma results from intrinsic tumor plasticity shaped by the microenvironment. Nat. Commun. 10, 1787 (2019).

50. Orihuela, R., McPherson, C. A. & Harry, G. J. Microglial M1/M2 polarization and metabolic states. Br. J. Pharmacol. 173, 649–665 (2016).

