## Supplementary material for "Spatial characterization of immune cell rewiring by TLR 7-targeting nanoparticle immunotherapy underlying response and resistance in glioma models": Suppl. Figures

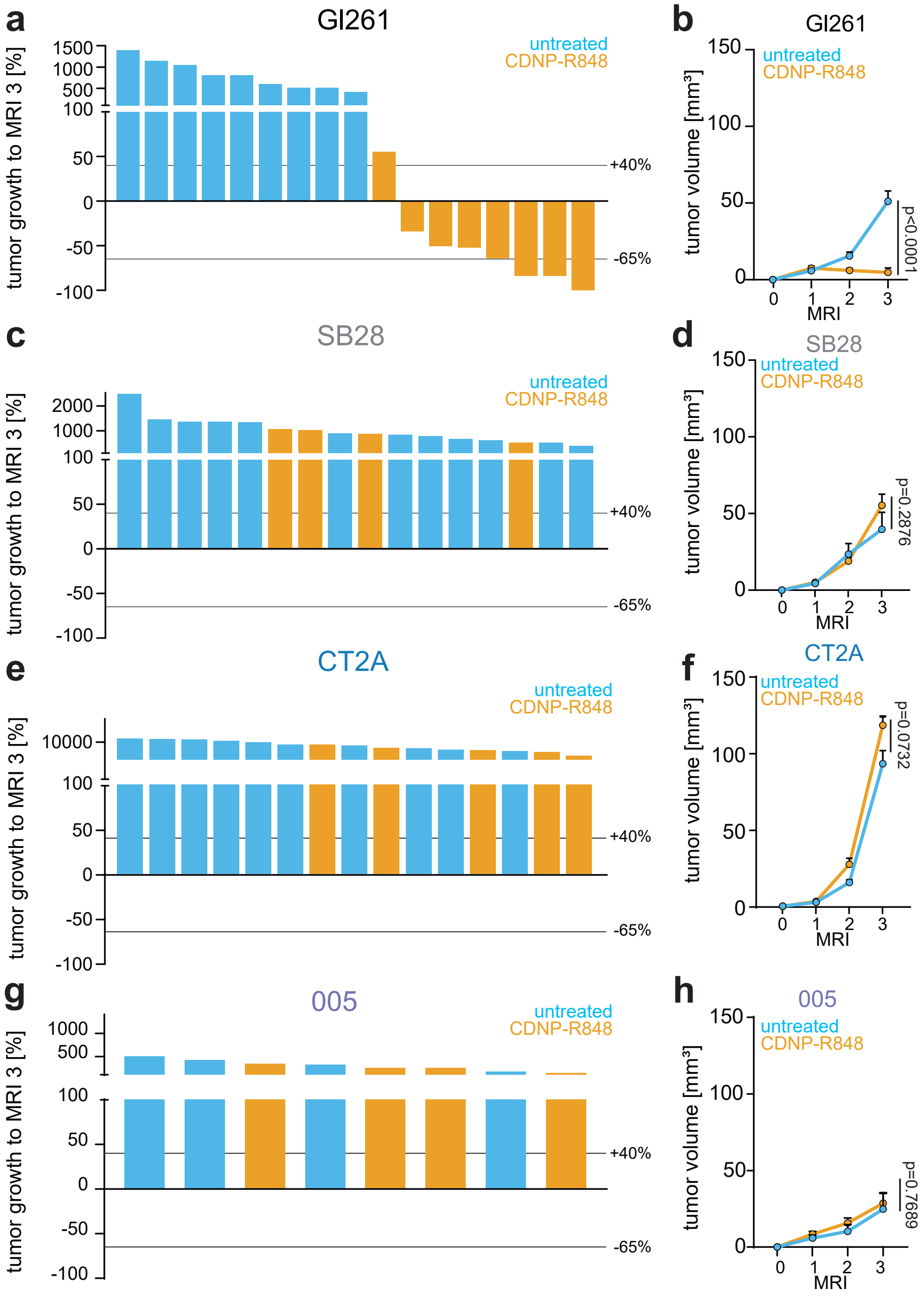


**Boztepe et al. Suppl. Fig 1**

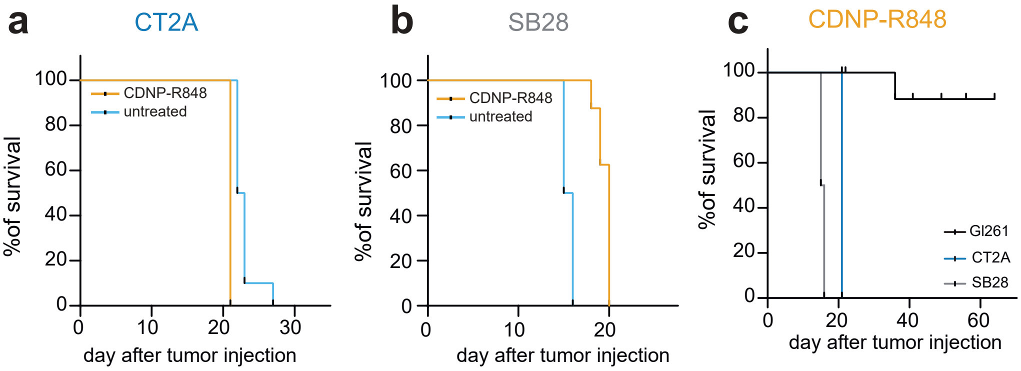


**Boztepe et al. Suppl. Fig 2**

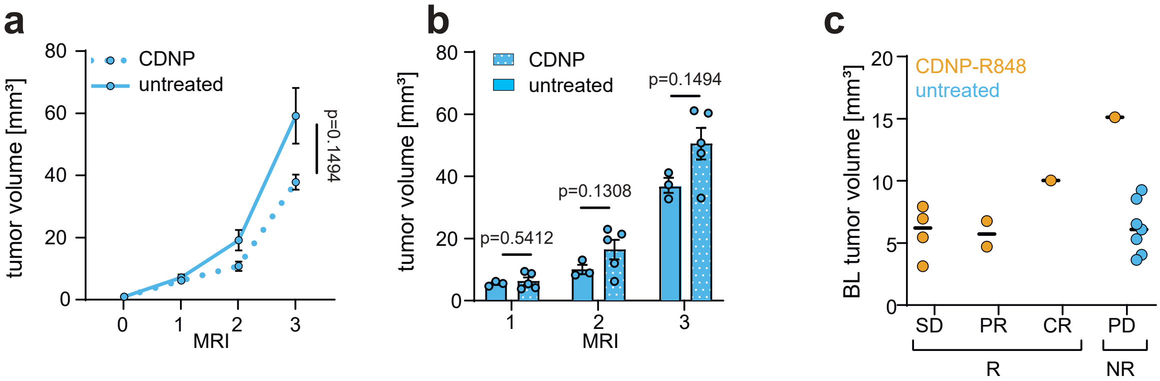


**Boztepe et al. Suppl. Fig 3**

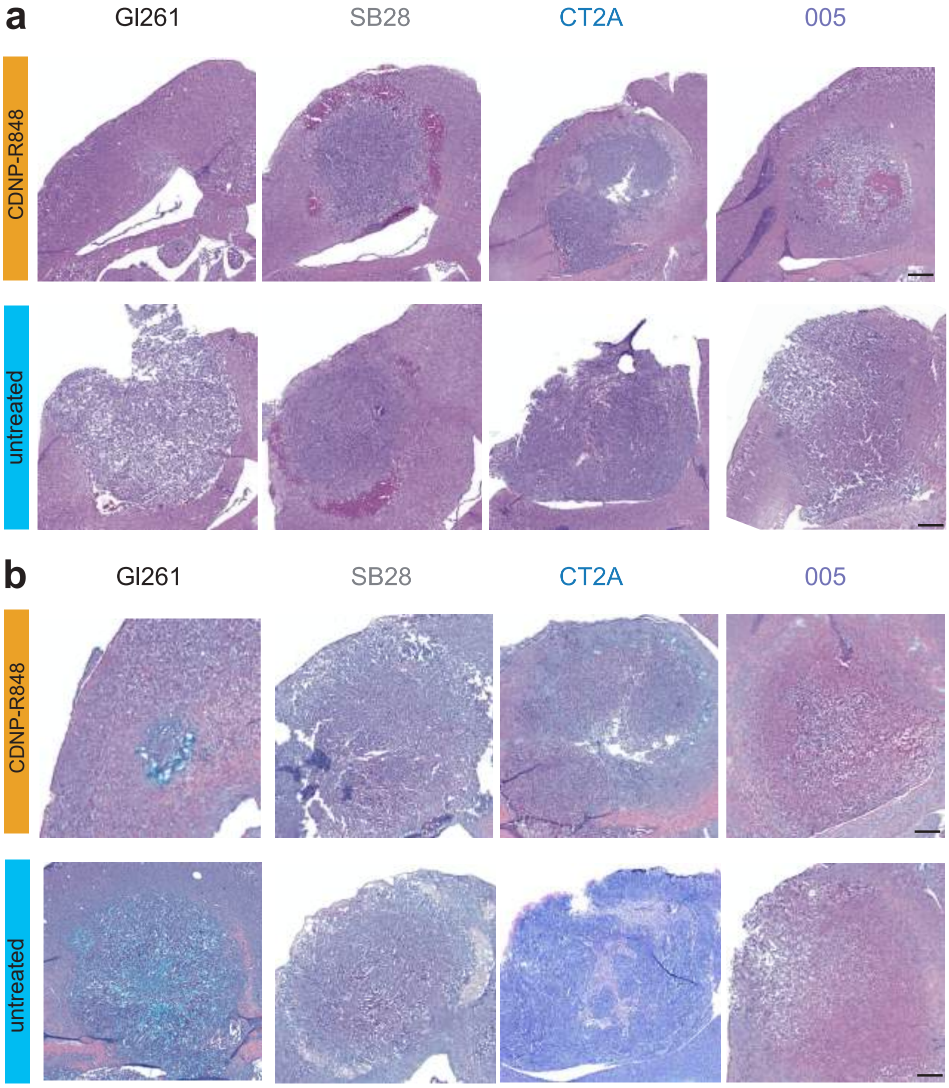


**Boztepe et al. Suppl. Fig 4**

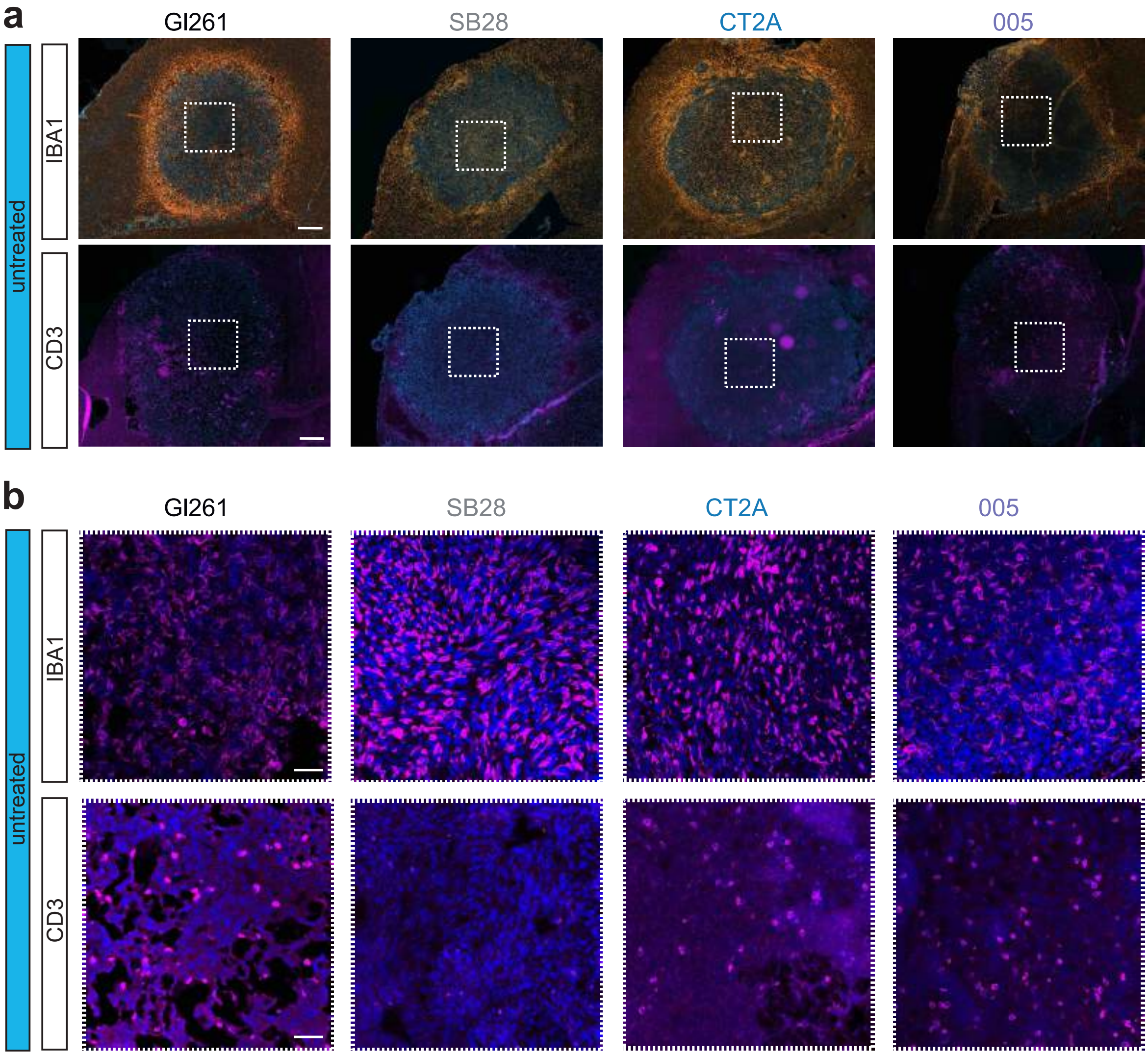


**Boztepe et al. Suppl Fig 5**

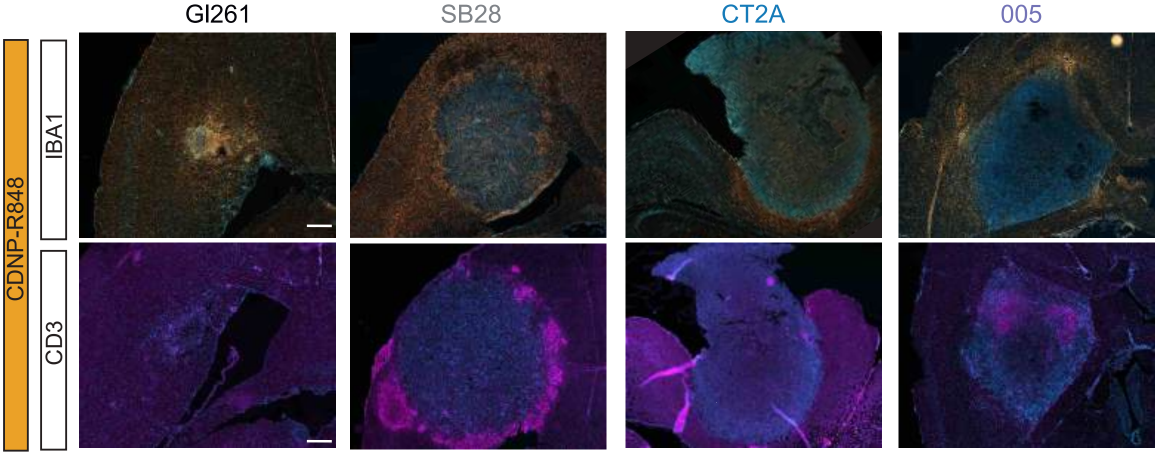


**Boztepe et al. Suppl Fig 6**

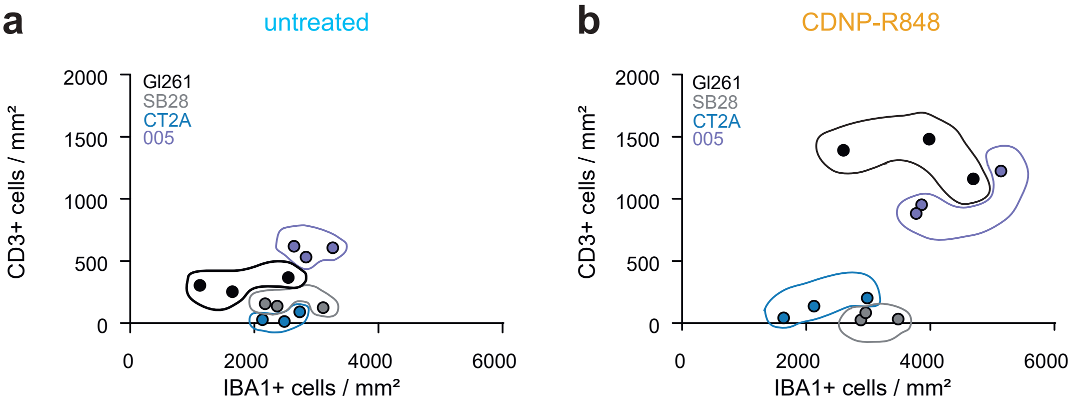


**Boztepe et al. Suppl Fig 7**

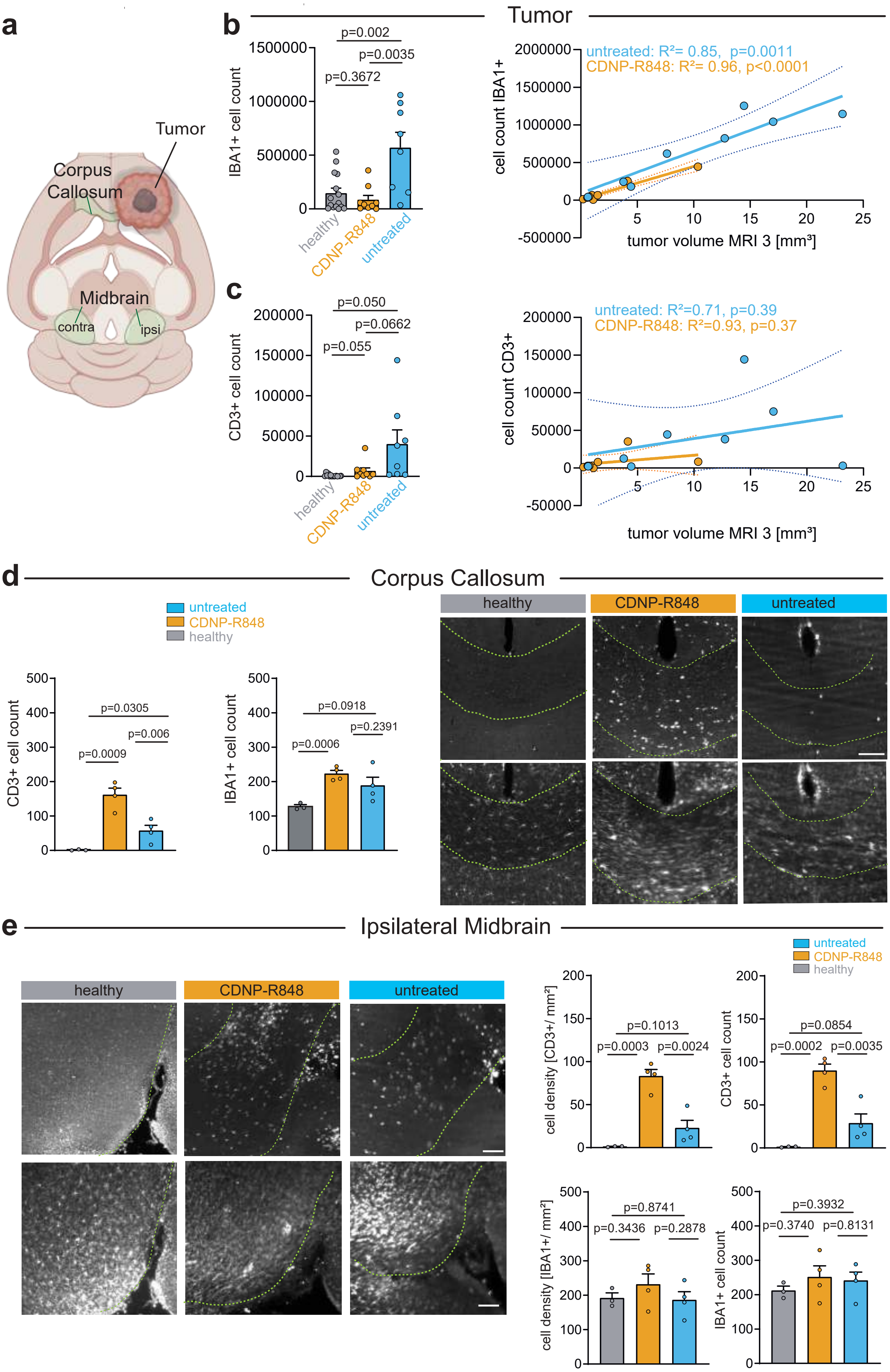


**Boztepe et al. Suppl Fig 8**

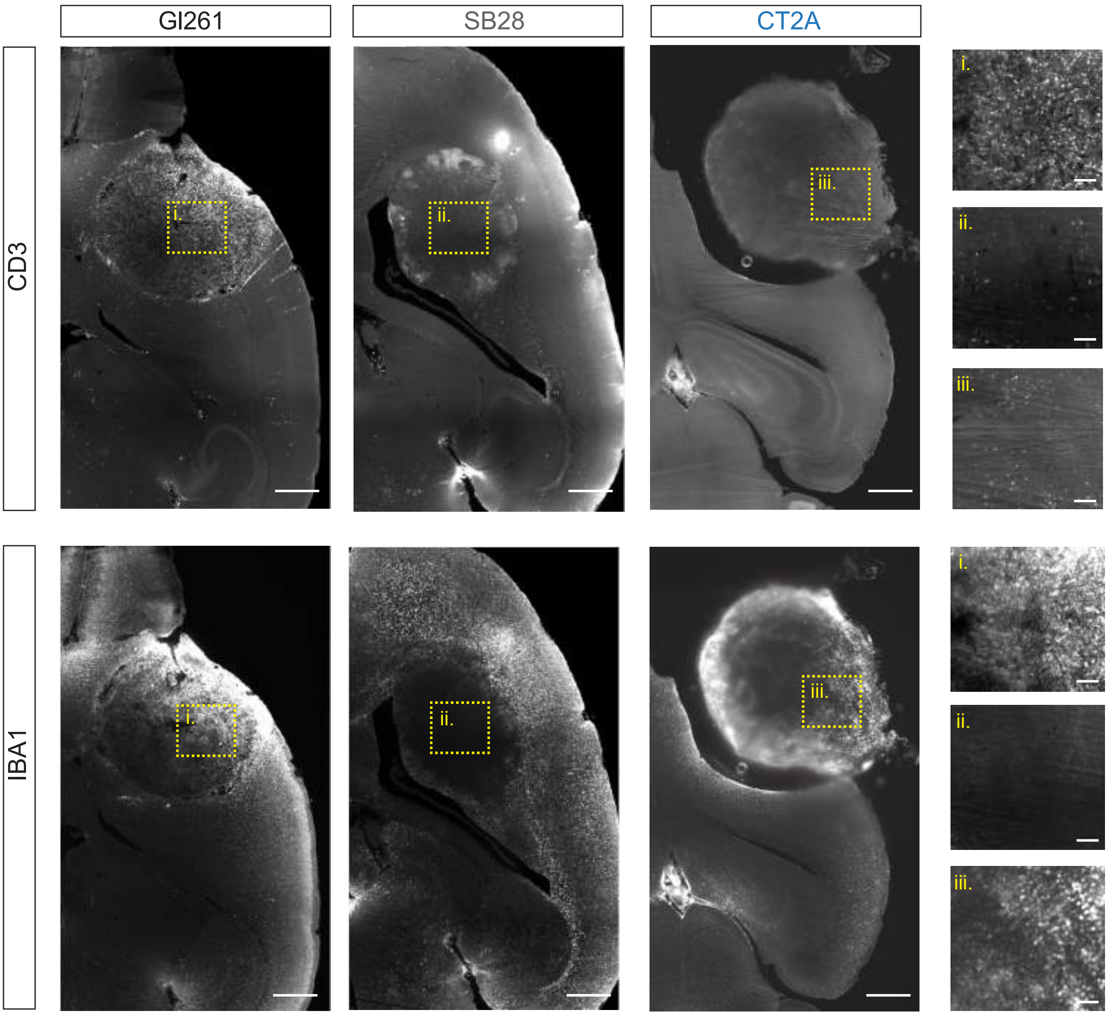


**Boztepe et al. Suppl. Fig 9**

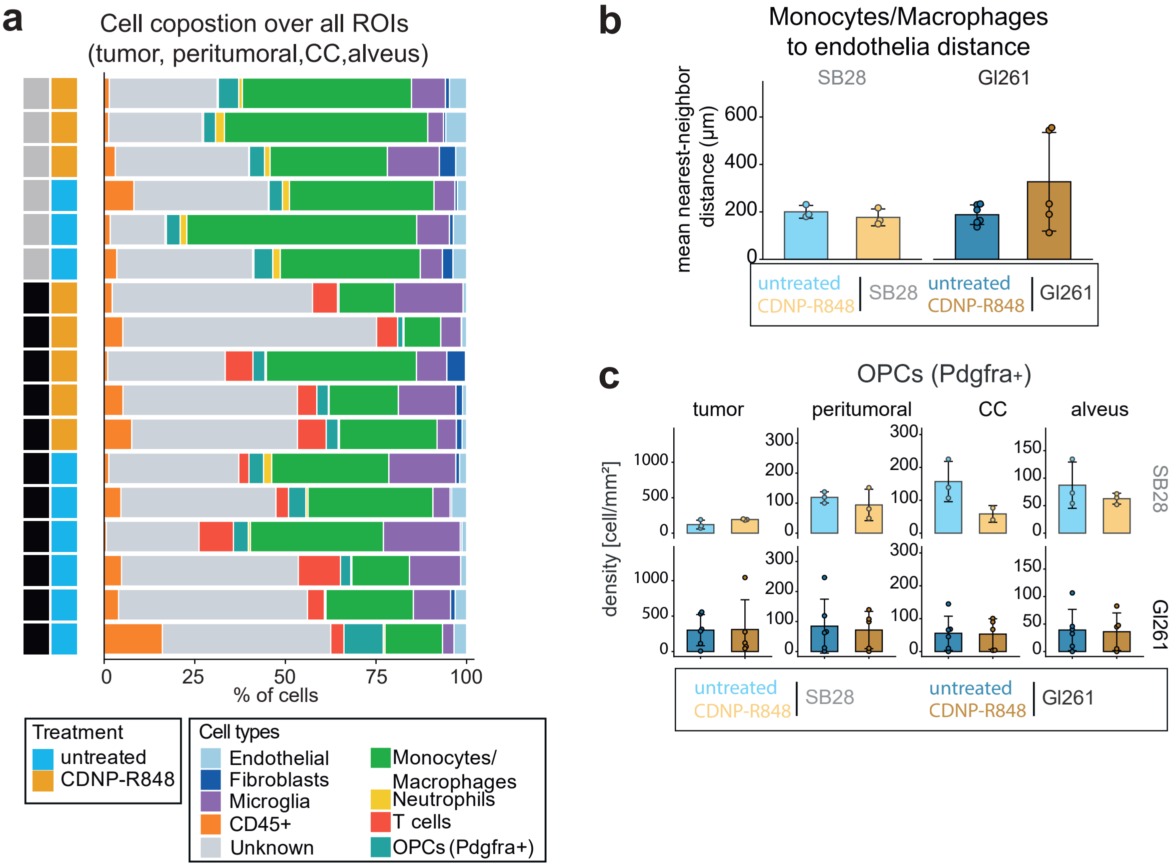


**Boztepe et al. Suppl Fig 10**

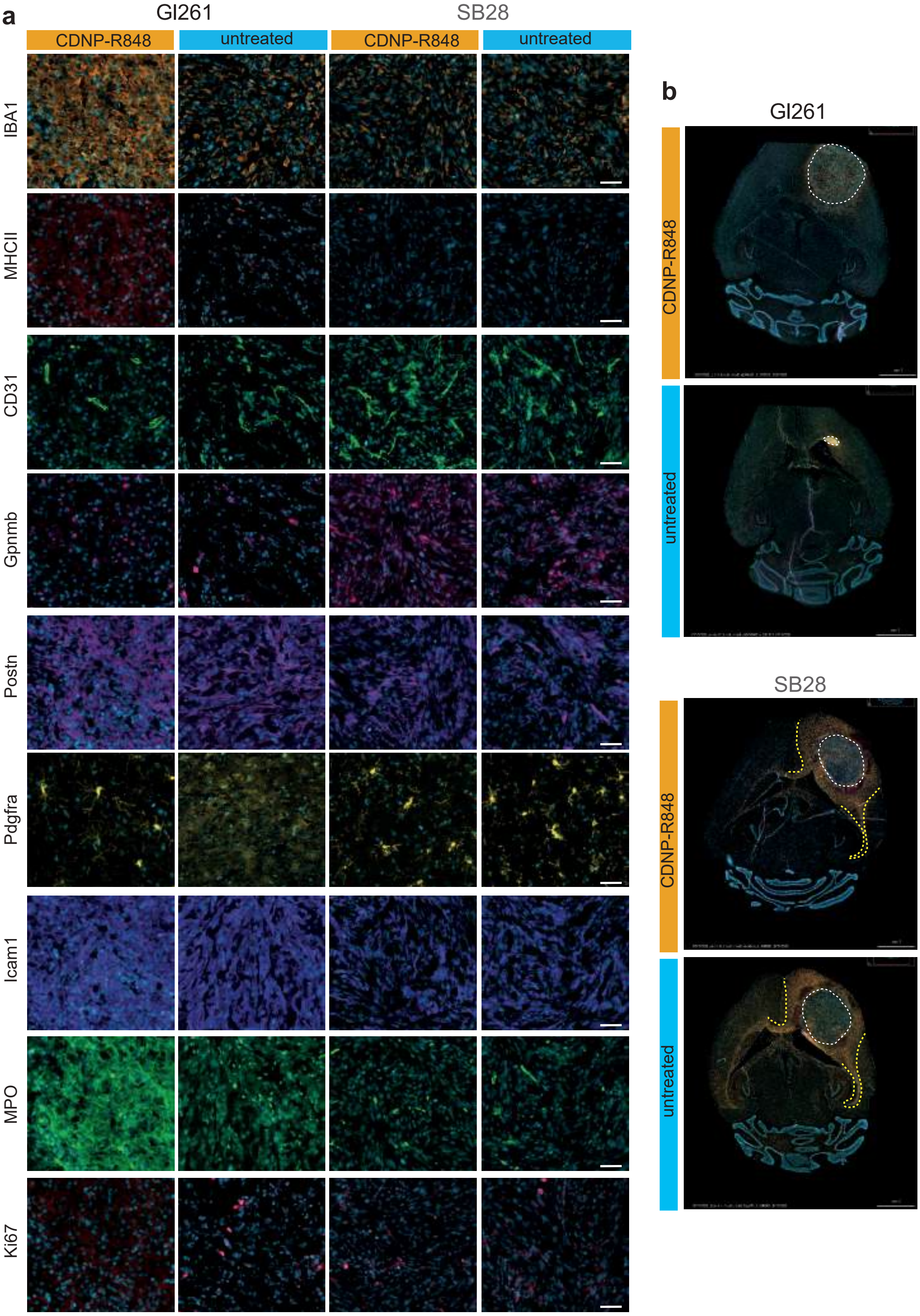


**Boztepe et al. Suppl. Fig 11**

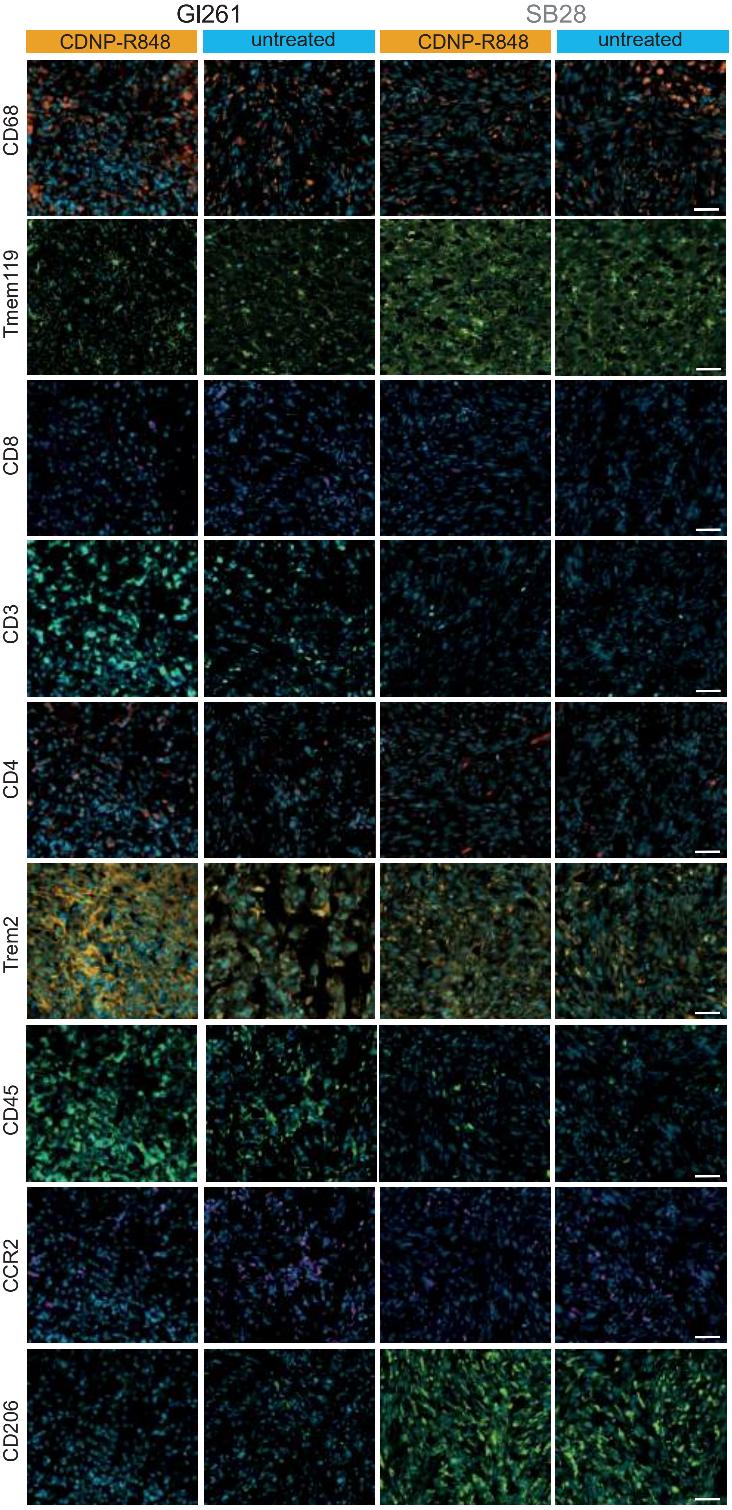


**Boztepe et al. Suppl. Fig 12**

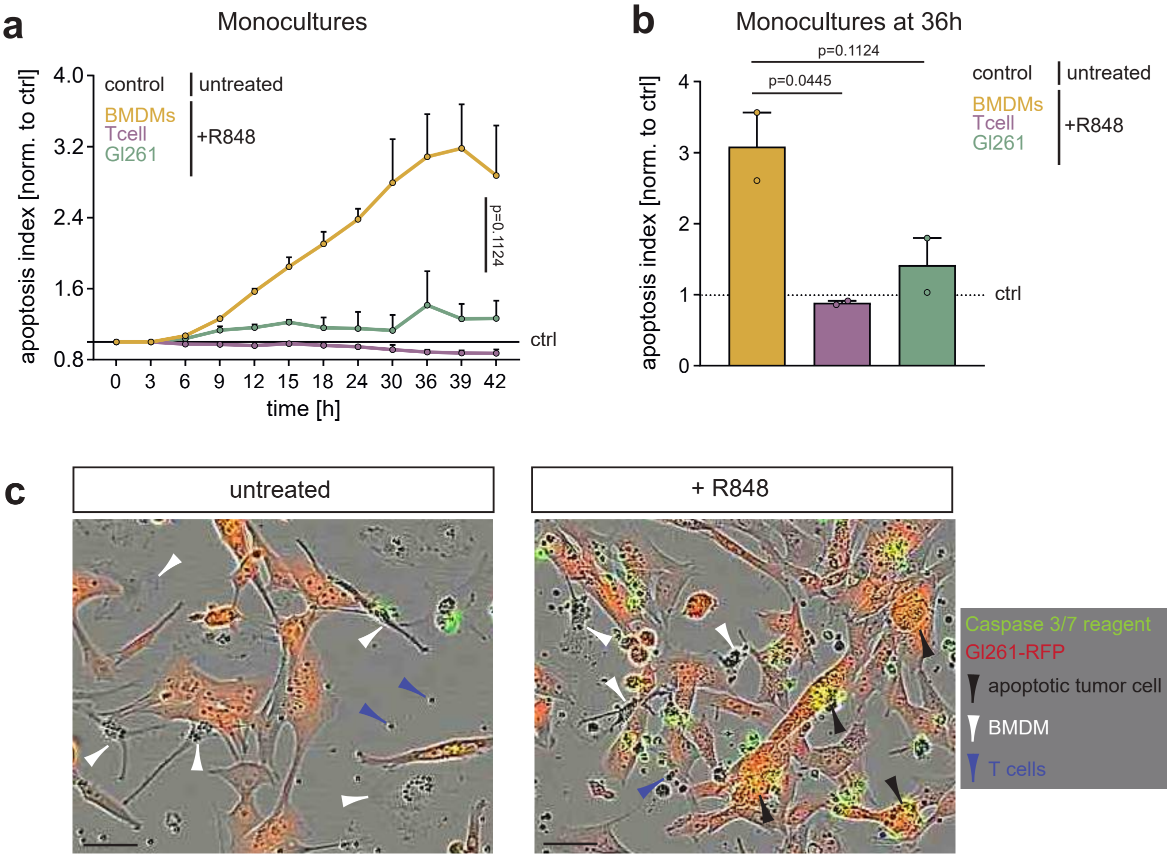


**Boztepe et al. Suppl. Fig 13**

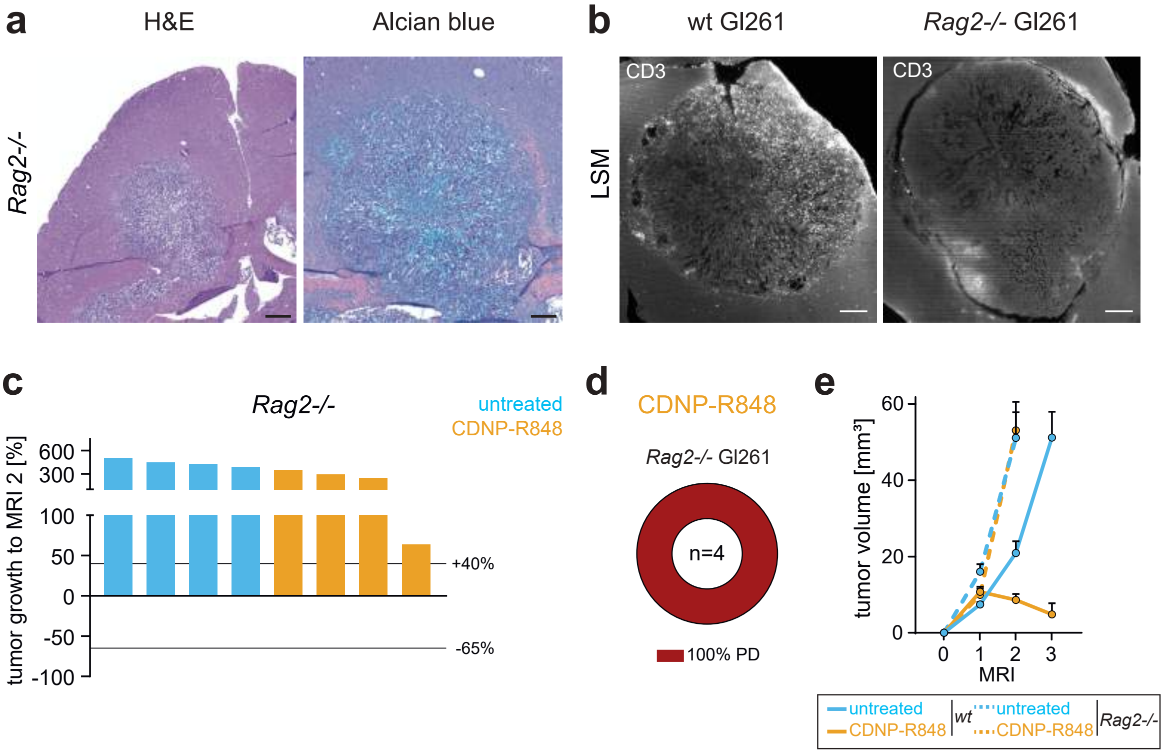


**Boztepe et al. Suppl. Fig 14**

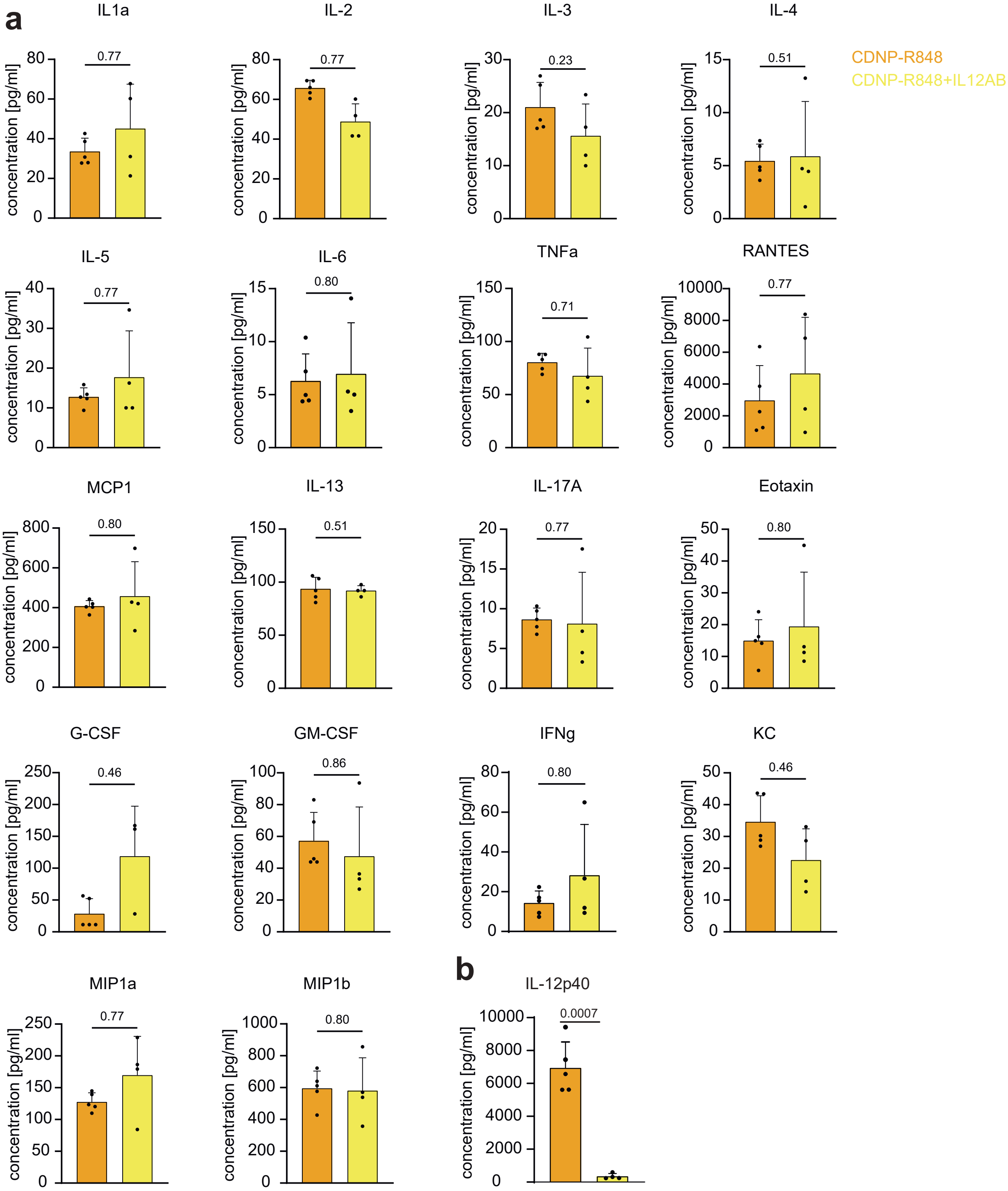


**Boztepe et al. Suppl. Fig 15**

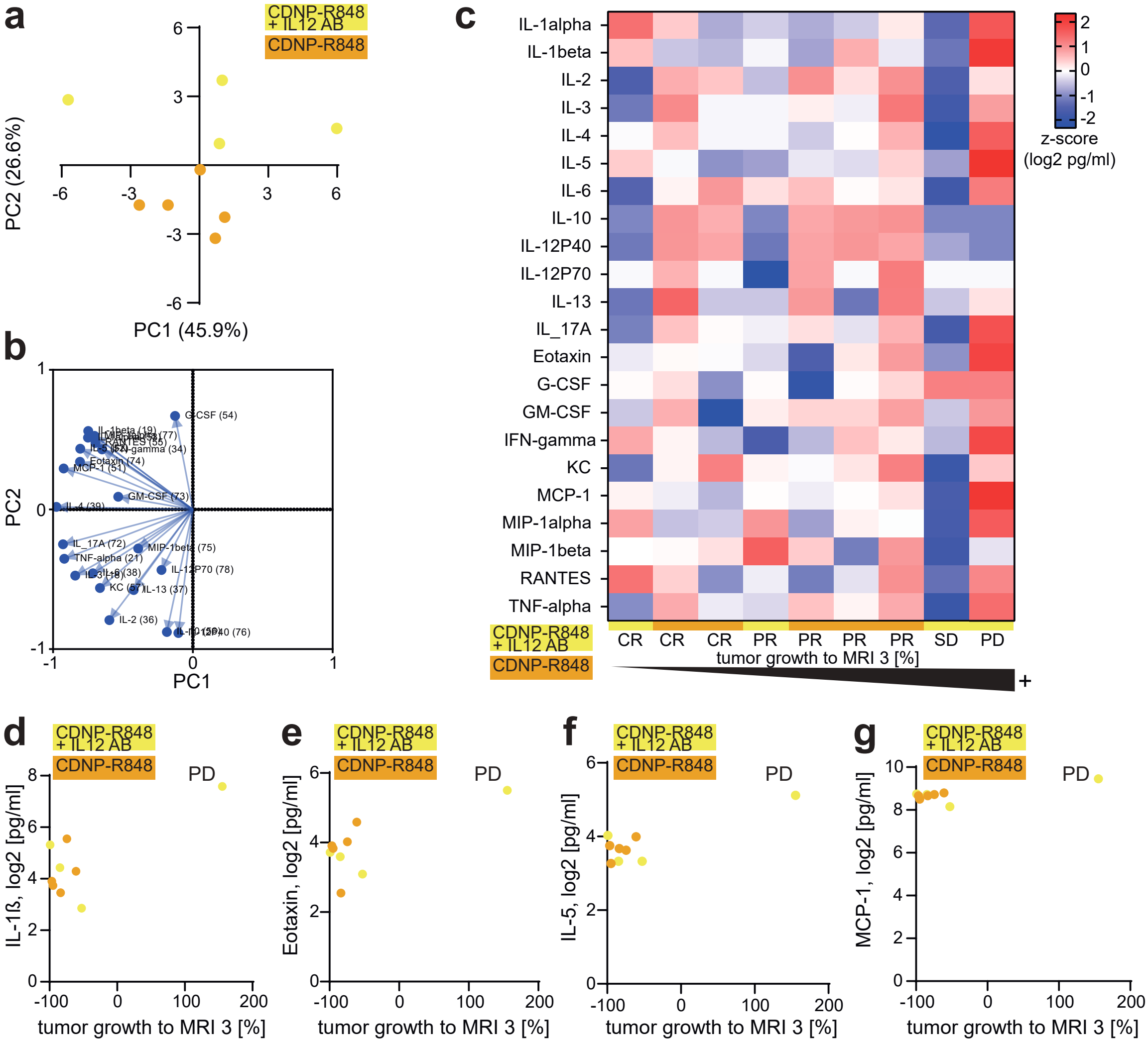


**Boztepe et al. Suppl. Fig 16**

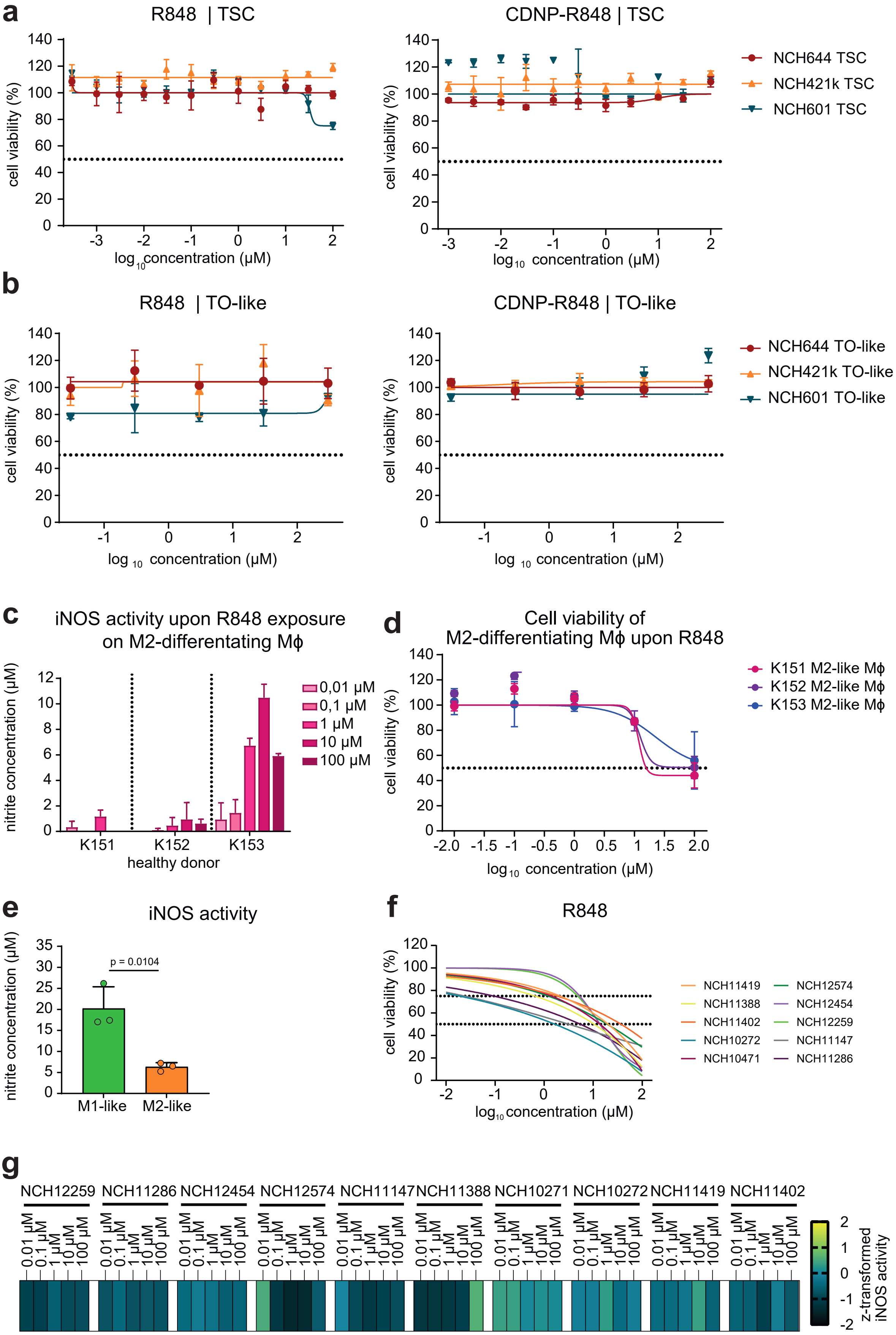


**Boztepe et al. Suppl. Fig 17**

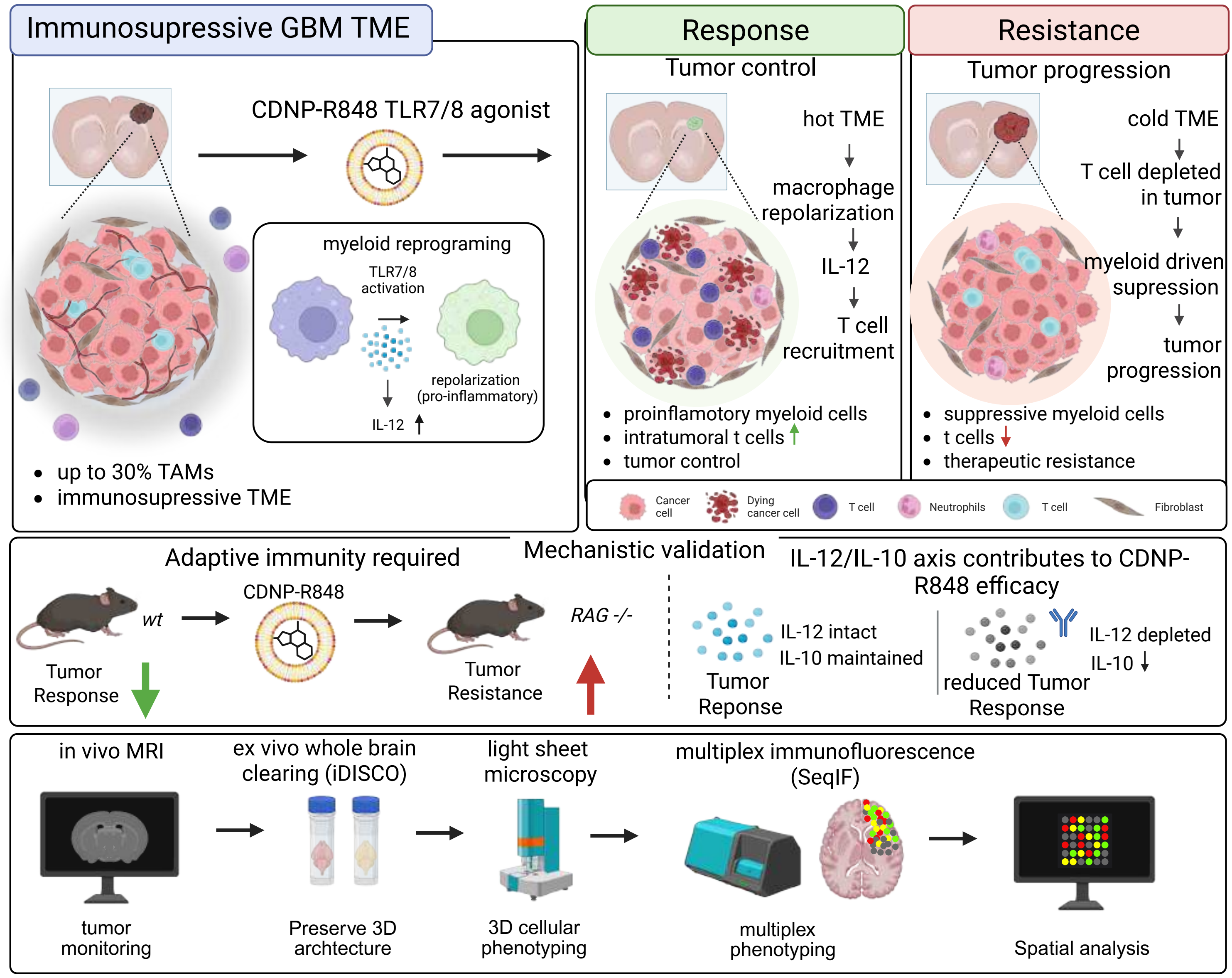

Immunosupressive GBM TME
CDNP-R848 TLR7/8 agonist
myeloid reprograming
TLR7/8 activation
repolarization (pro-inflammatory)
IL-12 ↑
• up to 30% TAMs
• immunosupressive TME
Response
Tumor control
hot TME
↓
macrophage repolarization
↓
IL-12
↓
T cell recruitment
• proinflamotory myeloid cells
• intratumoral t cells ↑
• tumor control
Resistance
Tumor progression
cold TME
↓
T cell depleted in tumor
↓
myeloid driven supression
↓
tumor progression
• suppressive myeloid cells
• t cells ↓
• therapeutic resistance
Cancer cell
Dying cancer cell
T cell
Neutrophils
T cell
Fibroblast
Mechanistic validation
Adaptive immunity required
wt
Tumor Response ↓
CDNP-R848
RAG -/-
Tumor Resistance ↑
IL-12/IL-10 axis contributes to CDNP-R848 efficacy
IL-12 intact
IL-10 maintained
Tumor Reponse
IL-12 depleted
IL-10 ↓
reduced Tumor Response
in vivo MRI
tumor monitoring
ex vivo whole brain clearing (iDISCO)
Preserve 3D archtecture
light sheet microscopy
3D cellular phenotyping
multiplex immunofluorescence (SeqIF)
multiplex phenotyping
Spatial analysis
